# GroupBreedR: using simulated annealing to optimise group allocation in captive breeding programmes

**DOI:** 10.64898/2026.12.10.773058

**Authors:** Sarin Tiatragul, J. Scott Keogh

## Abstract

1. Captive breeding programmes maintain insurance populations of many threatened species, but small captive populations are prone to inbreeding. For species that breed in groups, where several males and females share an enclosure and mate freely, managers must decide which individuals to house together, a task that becomes intractable by hand when the number of candidates and groups increases. Existing software either uses relatedness thresholds that cannot scale or an exact solver whose computational demands grow steeply with problem size.
2. We present GroupBreedR, an R package that uses simulated annealing to allocate candidates (eligible breeders) among enclosures, minimising within-enclosure relatedness alongside sex-ratio and enclosure-size targets, with optional terms for reproductive skew, same-sex (sire- or dam-unit) cohesion and between-institution transfer cost. It requires a relationship matrix, each individual’s identity and sex, and the number and composition of groups. We benchmarked it against SWINGER and the exact solver cobreeder on simulated pools of up to 1,600 candidates, a published southern pygmy perch (*Nannoperca australis*) dataset, and the critically endangered southern corroboree frog (*Pseudophryne corroboree*) at three Australian institutions, where we also compared it with genomically informed hand-picked allocations.
3. GroupBreedR returned a valid allocation at every simulated size, up to 128 groups. Given 2 h, cobreeder produced better allocations up to 16 groups but exhausted its 50 GB memory limit at 128 groups without returning one. GroupBreedR formed less related groups than SWINGER’s published perch solutions, and SWINGER returned no allocation for either of the two frog datasets we tried. For the frogs, GroupBreedR lowered mean male–female relatedness below that of the hand-picked allocations at all three institutions. Given 2 h and eight workers, cobreeder reached lower relatedness than GroupBreedR at two institutions and matched it at the third, but used 9–31 times as much memory. GroupBreedR finished each run within 7 min.
4. GroupBreedR gives good allocations within minutes on a standard computer and lets users trade relatedness against other management objectives. It is free, open-source, fits R-based population genetics workflows and applies to any group-breeding species with separate sexes.

## Introduction

Captive breeding programmes (CBPs) aim to maintain genetic diversity and minimise inbreeding — the mating of closely related individuals. Captive populations typically start from few breeding individuals, which by chance limits genetic diversity compared with large populations (Ralls & Ballou, 1986). Individuals in small populations, either as a result of fragmentation, bottleneck events or founder effects, also tend to be related, which increases the chance of inbreeding (Frankham et al., 2010). Inbred offspring risk inheriting duplicate deleterious alleles, which leads to a loss of fitness known as inbreeding depression (Hedrick & Kalinowski, 2000).

To manage inbreeding, CBP managers monitor kinship or relatedness with pedigrees (studbooks) or estimate it from molecular markers such as microsatellites or single nucleotide polymorphisms (SNPs), and use it to choose which individuals to breed together, a strategy known as mean kinship (Frankham et al., 2010; Galla et al., 2020; Hammerly et al., 2016). Applying mean kinship is straightforward when breeding pairs can be controlled, and software such as PMx supports pedigree-based management of such pairings (Lacy et al., 2012). However, many species in CBPs breed in groups, for reasons ranging from the benefits of social groups in the breeding season (Blay & Côté, 2001; McFadden et al., 2013; Scott et al., 2023) to welfare (Gooley et al., 2018) and space constraints (Péchy et al., 2015), and PMx is not designed for them. For these species, where several males and females share an enclosure and mate freely, the relatedness between co-housed males and females indicates the inbreeding risk of their offspring, so managers can instead assign individuals to groups in a way that minimises it (Wang, 2004). Doing this by hand becomes intractable because the number of possible group sizes and individual-to-group assignments grows very quickly with the number of candidates and enclosures.

We are aware of three main approaches to automate the process. First, SWINGER (Sandoval-Castillo et al., 2017) selects multi-male, multi-female groups that satisfy user-defined relatedness thresholds. Each constraint is therefore pass or fail rather than a trade-off, and individuals not selected are left unallocated. Second, the R package nprcgenekeepr (Raboin et al., 2026; Vinson & Raboin, 2015) assembles a single maximally unrelated group and cannot divide a population among enclosures of fixed capacity. Finally, constraint optimisation addresses SWINGER’s limitations by combining objectives such as relatedness, sex ratio and group size in one problem, which makes trade-offs between them explicit. Forshaw et al. (2025) formulated group allocation this way and solved it with the exact CP-SAT solver from Google’s OR-Tools, implemented in a Python script, cobreeder, which can in principle certify that a solution is optimal. To our knowledge, however, this formulation has been validated only by adoption in a single CBP of Galápagos giant tortoises (*Chelonoidis* spp.), without comparison to hand-picked or random allocations. How its performance changes with problem size, and with the computing resources available to a typical CBP, has also not been characterised, so whether certified optimality is attainable in practice remains an empirical question. Optimum contribution selection tools such as AlphaMate (Gorjanc & Hickey, 2018) and optiSel (Wellmann, 2019) limit coancestry by choosing each candidate’s contribution (Meuwissen, 1997), but they return mating plans rather than groups in which mating is uncontrolled.

Here we introduce GroupBreedR, an R package that formulates group allocation as a composite-objective problem and uses simulated annealing to find a solution. We add three optional objectives that are absent from existing formulations and motivated by our case study: reproductive skew, which weights each male’s contribution by how much of the offspring he is likely to sire; same-sex relatedness (male- and female-unit) cohesion, which enables future breeding decisions to be based on enclosure membership alone when genotyping funding is not guaranteed or parentage cannot be resolved; and the cost of moving animals between institutions. We evaluate GroupBreedR on simulated pools of up to 1,600 candidates to characterise scalability against cobreeder, and on the published southern pygmy perch (*Nannoperca australis*) dataset used to introduce SWINGER. We also evaluate it on an empirical dataset from the critically endangered southern corroboree frog (SCF; *Pseudophryne corroboree*), a species threatened by chytrid fungus (Hunter et al., 2010) and maintained as insurance populations (Lees et al., 2013) at three Australian institutions. There we compare it with SWINGER, cobreeder, pre-genomic and genomically informed hand-picked allocations, and a random baseline. We implement GroupBreedR natively in R so that it integrates with tools such as dartRverse (Gruber et al., 2018; Mijangos et al., 2022), which many conservation geneticists already use to prepare data, run quality control and estimate relatedness from SNP data.

## Materials and Methods

### The GroupBreedR algorithm

GroupBreedR is designed for sexually reproducing organisms with separate sexes recorded as male or female. By default, only male–female pairs contribute to relatedness, on the assumption that same-sex pairs cannot produce offspring and so carry no immediate inbreeding risk. The method is not designed for parthenogens, hermaphrodites or monoecious organisms.

The number of possible allocations grows combinatorially: placing *N* animals into *K* enclosures of *C* individuals each (*N* = *KC*) allows *N*!/(*C*!)*^K^* distinct allocations, about 2.4 × 10^92^ for 100 animals in 10 enclosures or about 2.4 × 10^87^ if each enclosure’s sex composition is fixed (e.g. 5 males and 5 females). Finding the optimum by enumeration is therefore infeasible, which motivates heuristics such as simulated annealing that examine a tiny fraction of the possible allocations. GroupBreedR allocates a set of candidates into *K* enclosures with simulated annealing, minimising a composite energy function *E* (lower is better), a weighted sum of three essential terms (equation 1):

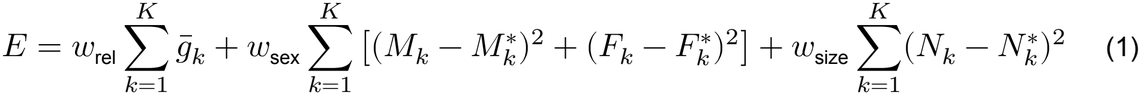

where each sum runs over all *K* enclosures. The terms penalise, in turn, relatedness, a mismatch with the desired sex composition, and a mismatch with the desired enclosure size. *ḡ_k_* is the mean relatedness among the male–female pairs in enclosure *k* (users can instead count all pairs of occupants with relatedness_pairs = “all”). *M_k_* and *F_k_* are the numbers of males and females in enclosure *k, M^*^_k_* and *F^*^_k_* their targets, *N_k_* = *M_k_* +*F_k_* is the total number of individuals and *N^*^_k_* its target. Users can set the weights *w* to reflect the importance of each term; by default *w*_rel_ = *w*_sex_ = *w*_size_ = 1, and a weight of zero ignores a term entirely.

These terms are “soft” constraints, so the search may trade a worse sex ratio or enclosure size for lower *E*. Users can instead set “hard” constraints on enclosure capacity, sex-ratio bounds (on *M_k_* − ***F****_k_*) and eligibility (which individuals may enter which enclosure) as arguments to allocate_groups; every allocation the search visits then satisfies them exactly, so they are never traded against *E*. If it cannot build a starting allocation that meets them, allocate_groups stops with an error or, where only the sex-ratio bounds are unmet, warns the user.

The search begins from a random allocation, a constraint-abiding random placement when hard constraints are set, or a user-supplied allocation (“warm start”). At each iteration it proposes swapping two individuals between enclosures. If individuals may be left out, it can also add, remove or exchange one with the unallocated pool; if everyone must be placed and there is spare room, it can also move one individual to another enclosure. A proposed move is accepted if it lowers *E*, and otherwise with probability exp(−Δ*E*/*T*), so the search explores widely while the temperature *T* is high and settles as *T* falls; *T* starts at 1 and is multiplied by 0.995 each iteration. allocate_groups_multistart repeats the search from several independent random starts and returns the lowest-energy allocation. The required inputs are a genomic relationship matrix (GRM) — a symmetric, individually labelled numeric matrix derived from SNP or pedigree data — each individual’s sex, the number of enclosures (*K*) and the per-enclosure targets. The output is the best allocation found, with its energy and a breakdown by term.

### Optional objective terms

Three further considerations that arise in practice are absent from existing group-allocation tools: reproductive skew, same-sex relatedness cohesion, and the cost of moving animals between institutions. GroupBreedR adds an optional term for each. With all three enabled the energy is (equation 2)

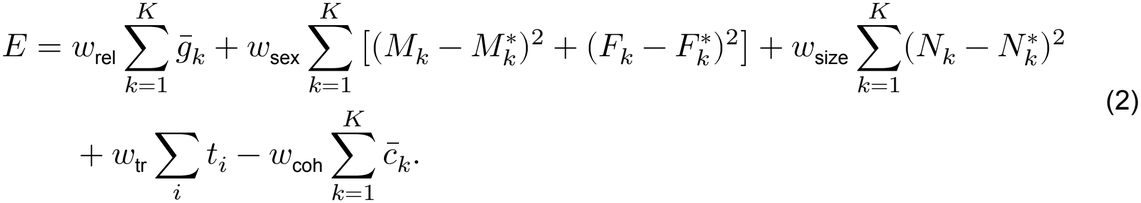

#### Reproductive skew

In many group-breeding animals a few males sire a disproportionate share of the offspring, so an enclosure’s inbreeding risk depends on its dominant males rather than the group average (Elsner-Gearing et al., 2024; Gooley et al., 2018; Kelleher et al., 2022; Moore et al., 2008; Scott et al., 2023). Passing allocate_groups() a named vector of per-male dominance scores (skew =) weights each male’s contribution to *ḡ_k_* by his score instead of counting him equally.

#### Cohesion

*c̄_k_* is the mean relatedness among an enclosure’s same-sex occupants (males by default, or females). It enters *E* with a minus sign as a reward, pushing the search towards enclosures whose males, or females, are close kin. When same-sex occupants are close relatives it matters little which member mates, so decisions about their offspring can be made from the identity of the parent group without re-genotyping (Jamieson et al., 2026).

#### Transfer cost

Multi-institution CBPs may exchange animals to increase genetic diversity (Allen et al., 2010; Margan et al., 1998), but every move incurs costs such as transport, disease risk and stress (Frankham, 2008; Gray et al., 2022; Marinkovich et al., 2016). Users supply each individual’s home institution (institution), the institution of each enclosure (group_institution) and a cost *t_i_* (transfer_cost) charged whenever individual *i* is placed outside its home institution (here *t_i_* = 1). The weight *w*_tr_ (default 0) is the reduction in relatedness a move must deliver to be worth making.

### Simulated data and scalability

To characterise how GroupBreedR and cobreeder scale with increasing problem size, we simulated candidate pools of up to 1,600 individuals with GroupBreedR’s simulate_candidates function. We assigned each candidate a sex (exact 50:50 split) and one of 10 families, and pairwise relatedness was drawn from within- and between-family distributions with means of 0.25 and 0.07, calibrated to the empirical SCF relatedness distribution (Supplementary Methods). We formed 2, 4, 8, 16, 32, 64, 80, 100 and 128 groups of five females and five males each from a pool 25% larger than the number of tank slots (26 to 1,600 candidates), so that both tools had to select which individuals to place and leave the remainder unallocated. We ran GroupBreedR’s function allocate_groups_multistart specifying five restarts of 200,000 iterations (running in parallel on five cores) and cobreeder (Forshaw et al., 2025) (GitHub commit 11e0d15, 18 September 2026) with eight parallel search workers, a 2 h time limit and a 50 GB memory limit, on a Linux workstation (13th Gen Intel Core i9-13900K, 24 cores / 32 threads) with 64 GB of memory, of which we reserved 14 GB for other work on the operating system. Following Forshaw et al. (2025), we pre-placed one highly unrelated individual in a fixed tank to reduce cobreeder’s search space. We ran each tool six times at every group count, the original run plus five repetitions with different seeds on the same simulated pool, and scored both on mean within-tank male–female relatedness.

### Benchmark dataset: SWINGER’s published example

To check that GroupBreedR makes allocations comparable to SWINGER, we reproduced the analysis in SWINGER’s published empirical data (Sandoval-Castillo et al., 2017), in which the tools form 11 breeding groups of two females and two males from 63 southern pygmy perch candidates. We ran GroupBreedR on the same relatedness matrix (five restarts of 200,000 iterations, repeated 20 times with different seeds) and scored each result by mean within-group relatedness, as in the published example, against 1,000 random allocations of the same individuals into 11 groups of two females and two males.

### Study system and empirical data

We tested GroupBreedR on the empirical dataset of the critically endangered SCF at three CBPs in Australia: Healesville Sanctuary (HS), Melbourne Zoo (MZ) and Taronga Zoo (TZ). SCF breed seasonally in multi-male, multi-female groups (McFadden et al., 2013): managers introduce males to breeding tanks to build nests and call, then introduce females, which choose among males and lay eggs in a male’s nest, where they are externally fertilised. Tank capacity ranges from 10 to 30 individuals, and the sex ratio is typically 1:1 or slightly female-biased, because females can be removed after laying while males remain to call throughout the season.

We estimated GRMs from DArTseq SNP genotypes with EMIBD9 (Wang, 2025) (Supplementary Methods) and used each individual’s ID and sex to align the GRM with the individuals in each CBP. We identified 683 eligible candidates (living, known-sex individuals): HS (113), MZ (231) and TZ (339) (Table S1). Three HS candidates were excluded for low individual call rate (< 0.60), leaving 680 individuals in the GRM.

### Benchmarking on empirical data

We compared GroupBreedR with the two published group-allocation tools, SWINGER and cobreeder, using mean within-tank male–female relatedness as the common quality metric. We did not benchmark nprcgenekeepr because it cannot represent enclosure capacities or group sizes (Raboin et al., 2026; Vinson & Raboin, 2015).

#### SWINGER

SWINGER forms a user-specified number of groups of a user-specified size and composition by enumerating same-sex combinations, discarding those that breach a relatedness cap, and searching for a set of groups that share no individuals; some candidates are left unallocated (Sandoval-Castillo et al., 2017). We ran it on the hand-picked TZ (*n* = 269, 13 groups) and HS (*n* = 95, seven groups) candidates, varying group size from two to six individuals per sex and the relatedness threshold from 0.005 to 0.15. For each run we recorded whether an allocation was returned, its wall-clock time and its peak memory under a 50 GB limit and a one-hour limit per run (Supplementary Methods).

#### cobreeder

We gave each tool the individuals, number of tanks, and number of males and females per tank from each institution’s 2026 hand-picked allocation, so the only thing either could change was which males and females shared a tank. We ran cobreeder on the same workstation and with the same version, memory limit and pre-placed individual as for the simulated data, using either one or eight search workers, each for 2 h and six runs per institution and worker count (the original plus five seeds). Because cobreeder reports its best allocation so far as it progresses, we recorded its allocation through time and ultimately at 2 h, with mean male–female relatedness, wall time, peak memory and how close it came to proving optimality (Supplementary Methods). To test whether more time improves quality, we also ran eight-worker cobreeder for up to 8 h at MZ and TZ (six runs each). We ran GroupBreedR with each tank’s size and male:female count fixed and only the relatedness term active (five restarts of 200,000 iterations, each from an independent within-sex shuffle of the hand-picked allocation), repeated 20 times per institution with different seeds, recording wall time and peak memory for every repetition. Unlike in the scalability runs, its restarts ran one after another (not in parallel), so its time and memory are not comparable between the two sections.

### Validation against institutional allocations

We compared GroupBreedR with three other allocations built from the same candidate pools: (1) the pre-genomic status-quo allocation (Lees et al., 2013), (2) the genomically informed hand-picked 2026 allocation and (3) a random baseline, at HS, MZ and TZ. One of the authors (acting as a consultant) made the 2026 hand-picked allocations for all three institutions from the same genomic data and before seeing any GroupBreedR output. For each combination we kept the number and identity of individuals pinned at the hand-picked 2026 allocation (*n* = 95, 217, and 269 for HS, MZ, and TZ, respectively). We also fixed the number of tanks and each tank’s capacity and required GroupBreedR to place all of them. Since we set each tank’s capacity to its realised occupancy, no individual could be left out. The pre-genomic allocation was a separate allocation with its own individuals and layout (for example, 99 individuals in seven tanks at MZ and 170 in 13 tanks at TZ, against 217 in 22 and 269 in 13 for the hand-picked allocation). Its tanks are not comparable with those of the other allocations, so we present the pooled institution mean as a reference point rather than a matched comparison.

We ran allocate_groups_multistart with five restarts of 200,000 iterations, in parallel on five cores, and kept the lowest-energy result, repeating this 20 times on disjoint sets of random seeds. We scored every allocation on the mean relatedness of its within-tank male–female pairs, per tank and pooled across the institution. To test whether allocations outperformed chance, we generated 1,000 random allocations per institution that preserved each tank’s occupancy and the eligibility rules (individuals shuffled among tanks irrespective of sex) and report their mean, 95% interval (2.5th–97.5th percentiles) and the proportion of draws at or below each allocation’s relatedness.

### Demonstrating the optional terms

We demonstrated the optional terms on the MZ candidates (*n* = 231) and their 22-tank 2026 layout (Supplementary Methods). For reproductive skew we used the number of eggs in a male’s nest as his dominance proxy and compared allocations with every male weighted equally or by egg count. For cohesion we varied *w*_coh_ over {0, 0.1, 0.25, 0.5, 1, 2, 5}, clustering males and females separately, and compared the unweighted allocation with a demonstration weight of *w*_coh_ = 0.25. For transfer cost we pooled all three institutions’ animals and tanks into one hypothetical 618-slot facility, varied *w*_tr_ over {0, 0.005, 0.02, 0.1}, and recorded cross-institution moves and per-tank male–female relatedness.

### Animal ethics

We collected samples from captive animals at Healesville Sanctuary, Melbourne Zoo and Taronga Zoo under animal ethics approvals from Zoos Victoria AEC protocol ZV22007 and Taronga Zoo AEC protocol 4a/10/24.

### Use of LLMs

We used Claude Sonnet 5.5 (Anthropic) to assist with generating R code for GroupBreedR and to improve clarity and conciseness of the manuscript text. The corresponding author takes full responsibility for the content of the manuscript, including any AI-generated code.

## Software and data availability

GroupBreedR is free and open source (GPL ≥ 3) at https://github.com/stiatragul/GroupBreedR, with a tutorial that works through a complete analysis of a simulated example dataset. The relatedness matrix, individual metadata (with recoded IDs), analysis scripts and results are archived on Zenodo (https://doi.org/10.5281/zenodo.25074165).

## Results

### Scalability on simulated data

Given 2 h, GroupBreedR returned a valid allocation at every group count from 2 to 128 groups, whereas cobreeder did so up to 100 groups (1,250 individuals) but not at 128 (1,600 individuals; Fig. 1). cobreeder produced lower-relatedness allocations than GroupBreedR up to 16 groups — 0.035 vs 0.036 at 2 groups (where it proved optimality), 0.021 vs 0.026 at 4 groups, 0.014 vs 0.019 at 8 groups, and 0.011 vs 0.013 at 16. However, from 32 groups on, cobreeder produced higher-relatedness allocations than GroupBreedR, and the difference increased with group count: 0.013 vs 0.011 at 32 groups, 0.024 vs 0.012 at 64 groups, 0.030 vs 0.013 at 80 groups, and 0.042 vs 0.013 at 100 groups (Fig. 1 a, Table S3). Run-to-run variation (six runs of each tool) was small next to these differences (SD up to 0.004 for cobreeder and 0.003 for GroupBreedR), and the ranges did not overlap at any group count above two.

**Fig. 1.**
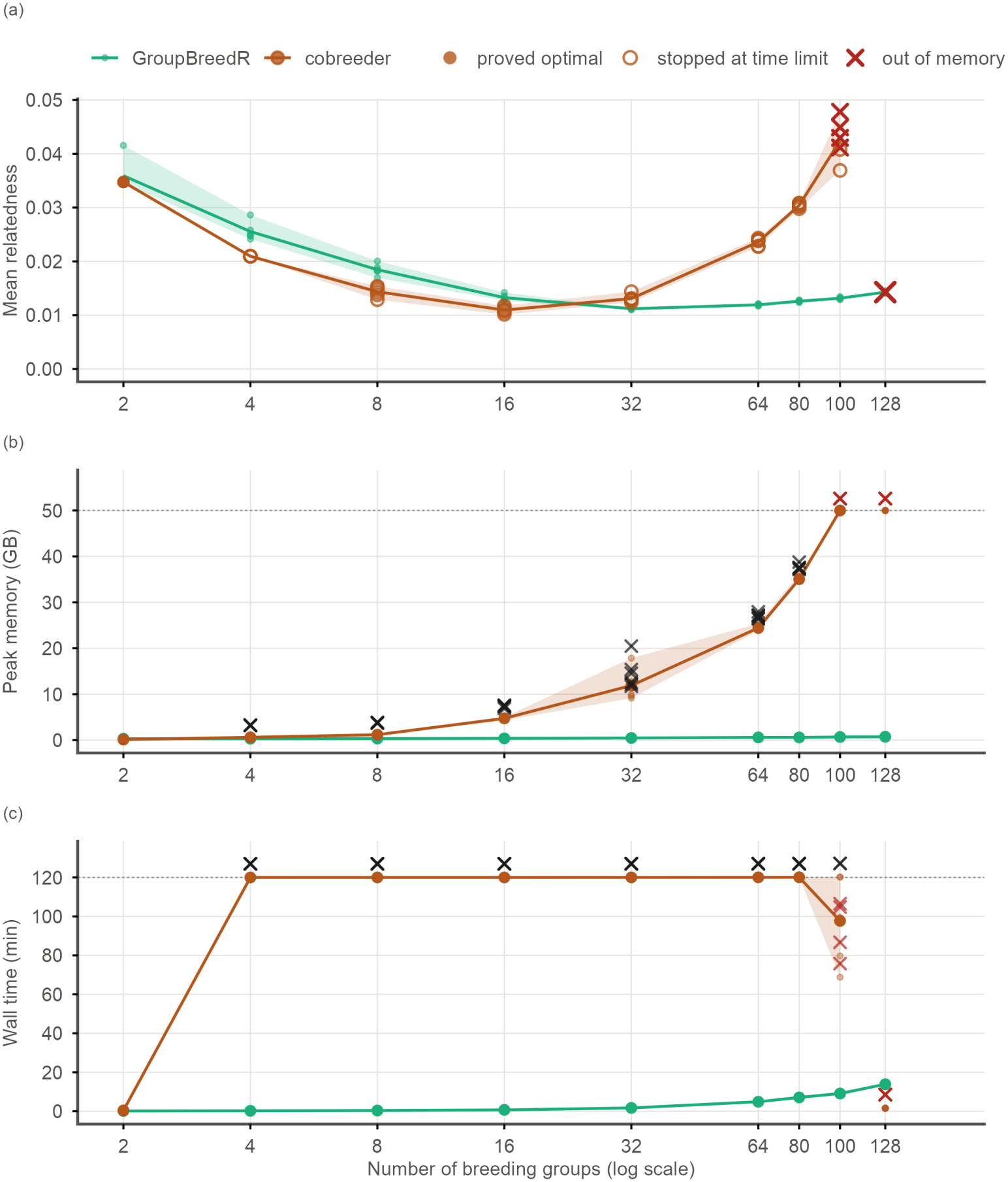
Given 2 h, cobreeder matched or outperformed GroupBreedR up to 16 groups, but GroupBreedR scales to larger problem sizes. Performance based on simulated dataset of five females and five males per group, with 25% more candidates than enclosure slots. **(a)** Mean male–female relatedness (line, mean; band, range; points, six runs per tool). Open circles indicate runs where cobreeder reached its 2 h limit; filled circles show runs where it proved optimality. **(b)** Peak memory (dashed line: 50 GB limit). **(c)** Wall time (dashed line: 2 h limit). Black crosses represent runs that reached the time limit; red crosses are runs that exceeded the memory limit.

cobreeder ran to its 2 h limit while still improving at every group count from 4 to 80 groups. Its peak memory use was 0.1 GB at two groups but rose to 24 GB at 64 and 35 GB at 80 (Fig. 1 a-c). At 100 groups, four of six runs exceeded the 50 GB memory limit after 69–100 min, returning the best allocation they held, and the other two reached the time limit. At 128 groups all six runs exceeded the memory limit after about 1.5 min with no allocation. In contrast, GroupBreedR finished every run, including 128 groups, in about 14 min or less using under 0.75 GB of memory (Table S3).

### Benchmarking against SWINGER

On SWINGER’s published pygmy perch example, GroupBreedR formed the same 11 groups of two females and two males with a mean within-group relatedness of −0.207 (range across 20 repetitions −0.214 to −0.202), compared with −0.173 and −0.175 reported by SWINGER (Sandoval-Castillo et al., 2017) and −0.020 (95% interval −0.056 to 0.024) for 1,000 random groupings of the same individuals (Fig. S2). SWINGER failed to run at the scale of either the TZ (*n* = 269, 13 groups) or the HS (*n* = 95, seven groups) datasets across any group size or relatedness threshold. Strict thresholds returned “no valid grouping” within 2 min, while more lenient thresholds exhausted the 50 GB memory limit after 17–20 min without a valid result (Fig. S3a). GroupBreedR allocated both candidate lists into groups of two to six individuals per sex in under 3 min using under 0.20 GB (Fig. S3).

### Benchmarking against cobreeder on empirical data

Given 2 h, eight-worker cobreeder reached lower mean relatedness than GroupBreedR at HS and MZ and the same at TZ (Fig. 2): 0.026 vs 0.031 at HS, 0.040 vs 0.049 at MZ and 0.023 vs 0.023 at TZ. At HS and MZ all six cobreeder runs were below the lowest of the 20 GroupBreedR repetitions. At TZ the ranges overlapped (0.022–0.024 for both tools) and two of six cobreeder runs were below the GroupBreedR mean. Variation within each tool was small (SD 0.0005–0.0007 for cobreeder, 0.0005–0.0013 for GroupBreedR). Both tools produced lower relatedness than the hand-picked allocation at all three institutions (0.074, 0.091 and 0.060 at HS, MZ and TZ). With a single worker, 2 h yielded mean relatedness of 0.033 at HS (range 0.026–0.051, with five of six runs equal to or less than the upper end of the GroupBreedR range), 0.081 at MZ (0.067–0.091) and 0.067 at TZ (0.064–0.067), which was worse than GroupBreedR at MZ and TZ and, at TZ, above the hand-picked allocation (Table S2).

**Fig. 2.**
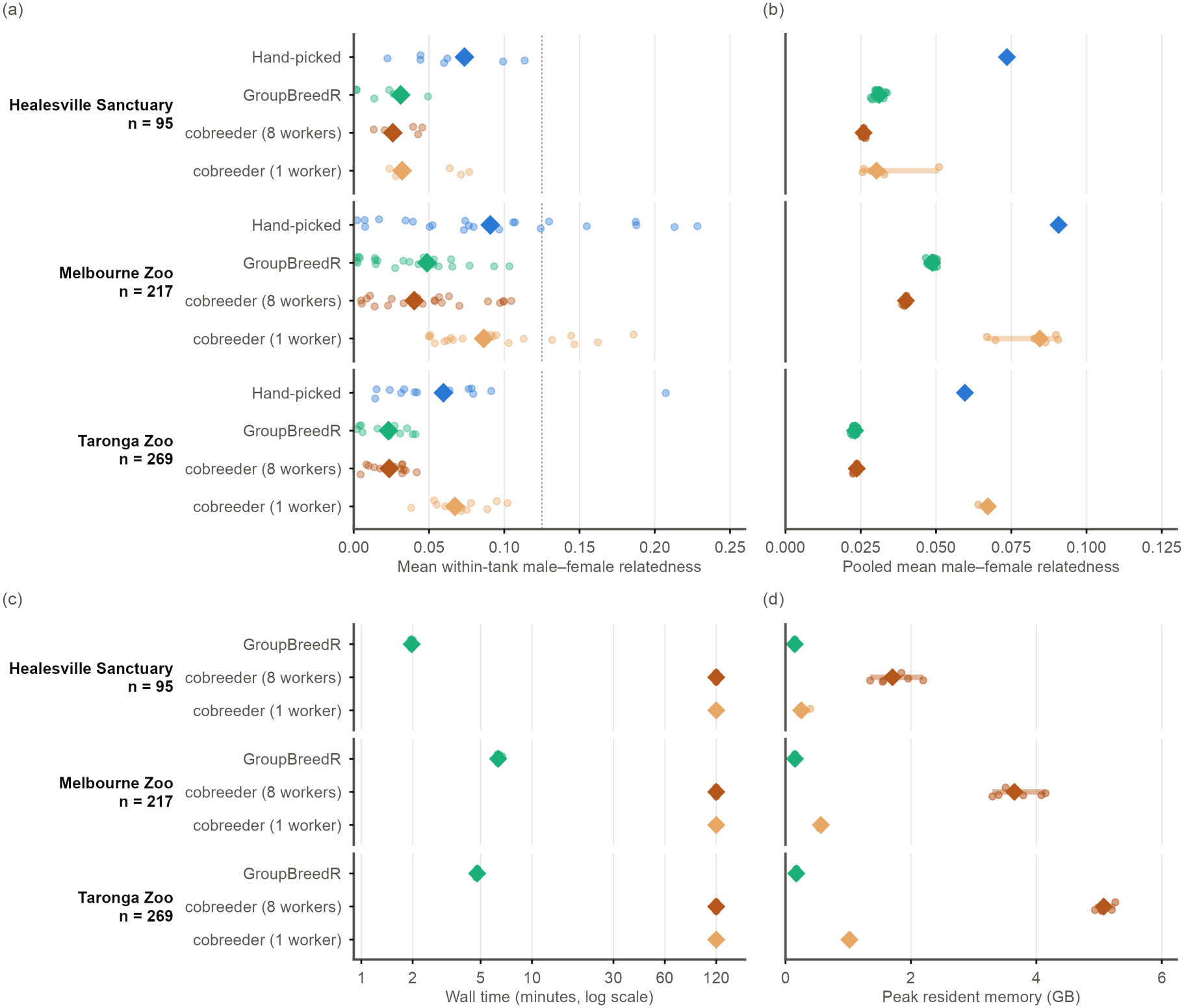
GroupBreedR allocations are comparable to cobreeder but use less memory and time. **(a)** Mean within-tank male–female relatedness per institution: one point per tank for the run closest to each tool’s median, and a diamond at the pooled mean. Dashed line: half-sibling relatedness (0.125). **(b)** Pooled mean for every GroupBreedR repetition (*n* = 20) and cobreeder run (*n* = 6); diamond, median; bar, range. **(c)** Wall time and **(d)** peak memory used.

Because cobreeder can be stopped at any time and returns its best allocation so far, we also followed its allocation through time (Fig. S4). At HS, eight workers yielded their final allocation within the first hour in every run, and still did not prove optimality. At MZ, cobreeder was below the GroupBreedR mean after 5 to 9 min in every run, and yielded mean relatedness of 0.039 (0.038–0.040) after 8 h. At TZ it first passed the GroupBreedR mean after 1.3 to 4.8 h (median 3.3 h) and reached mean relatedness of 0.022 (0.021–0.022) after 8 h. Peak memory of eight-worker runs ranged from 1.4 GB at HS to 5.3 GB at TZ over the first 2 h (Fig. S5).

GroupBreedR completed each run in about 2 to 6.7 min using under 0.18 GB, with little variation across all 20 repetitions. Every cobreeder run used its full 2 h and peaked at 0.2–0.6 GB with one worker and 1.4–5.3 GB with eight workers, so eight-worker cobreeder used about 9 to 31 times as much memory as GroupBreedR (Fig. 2).

### Validation against institutional allocations

We compared GroupBreedR allocations with the pre-genomic and hand-picked 2026 allocations at each institution, and with a random baseline, scoring each by mean within-tank male–female relatedness (lower is better). Both GroupBreedR and the hand-picked allocation had lower relatedness than the mean of 1,000 random allocations at every institution, and both fell below every one of the 1,000 random draws (Fig. 3). The hand-picked allocation improved on the pre-genomic allocation at MZ (mean relatedness 0.145 to 0.091), where the pre-genomic tanks were no better than random, but changed little at HS (0.076 to 0.074) and TZ (0.059 to 0.060), where the pre-genomic allocation was already well below the random baseline.

**Fig. 3.**
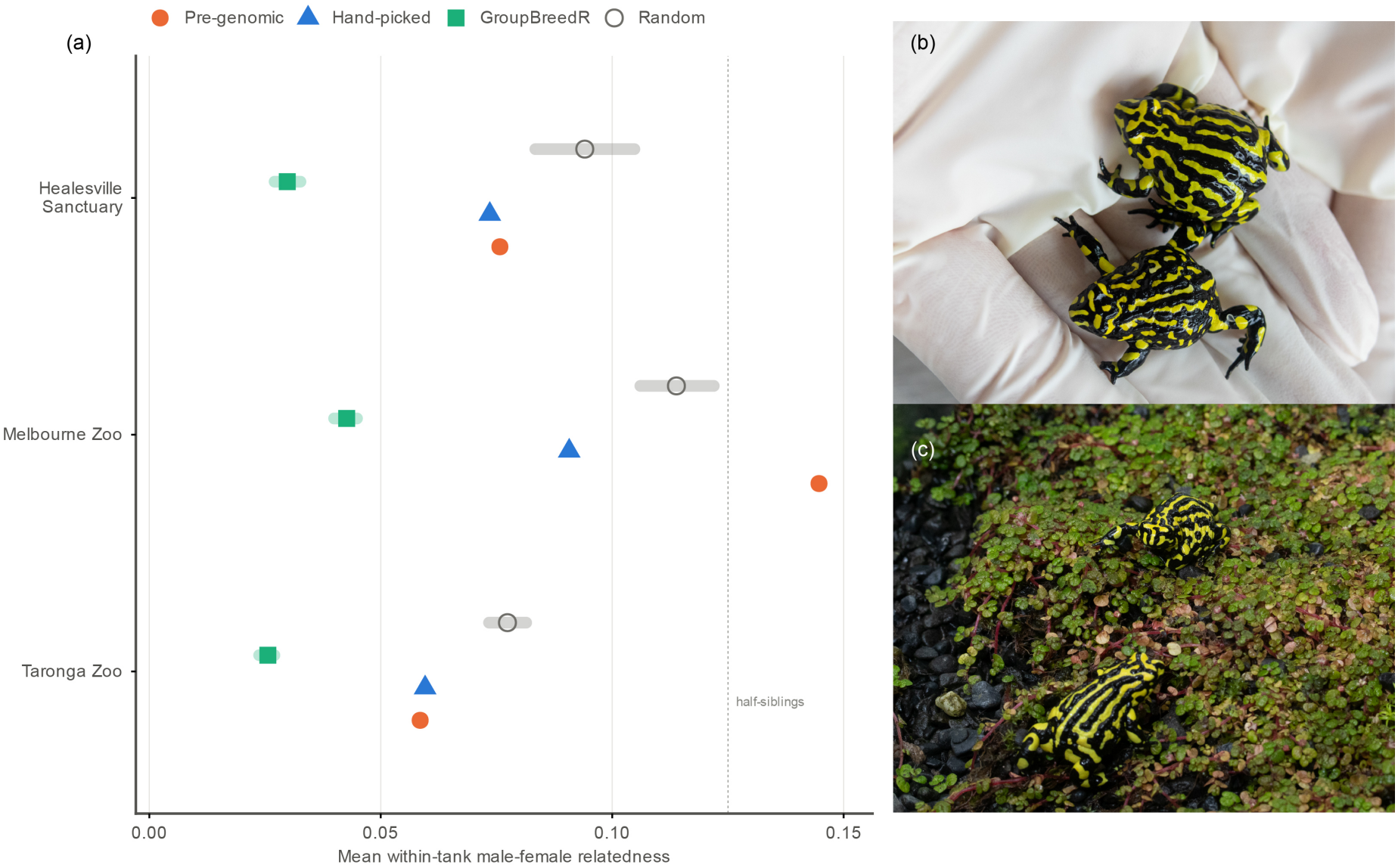
GroupBreedR allocations for southern corroboree frogs yielded lower within-tank relatedness compared to the pre-genomic baseline and random allocations at three institutions. **(a)** Mean relatedness over every within-tank male–female pair. Hand-picked, GroupBreedR and random allocations used the same individuals and tank layout; the pre-genomic allocation is a separate historical allocation. GroupBreedR: square, mean; green band, range over 20 repetitions. Random: open circle, mean; grey band, 95% interval of 1,000 allocations. Dashed line: half-sibling relatedness (0.125). **(b, c)** Southern corroboree frogs at Taronga Zoo.

GroupBreedR outperformed the hand-picked allocation at all three institutions, reducing mean relatedness from 0.074 to 0.030 at HS (range 0.027–0.033 over 20 repetitions), 0.091 to 0.043 at MZ (0.040–0.045) and 0.060 to 0.026 at TZ (0.024–0.027). The reduction was consistent across tanks rather than driven by a few: GroupBreedR scored lower relatedness than the hand-picked allocation in a median of 34 of 42 tanks (31–37 across repetitions; 36 of 42 on the per-tank median shown in Fig. S1).

### Optional objective terms

#### Reproductive skew

Weighting each MZ male’s contribution by his 2026 nest egg count dispersed the dominant sires across more tanks (Fig. S9). Under equal weighting they occupied 10 of the 22 tanks, three of which held three dominant sires each. Under skew-weighting, they occupied 13 tanks and only one tank held three dominant males. The distribution of all 51 sires across tanks remained unchanged (mean 2.6 per tank, maximum five under both weightings), so only the highest-output males moved. For these males, mean relatedness to the co-housed females decreased from 0.040 to 0.032 (−20%), with 13 of 18 changing tank. This reduction for the dominant males is traded off against the population-wide mean relatedness: unweighted mean male–female relatedness rose 10.5%, mostly for lower-output sires (+31%), while the 52 males with no 2026 record were largely unaffected (−6%). Weighted by realised egg output, the net change was −2.4%.

#### Cohesion

At *w*_coh_ = 0.25, mean within-tank male–male relatedness was 23% higher than in the unweighted allocation (0.19 to 0.23), at the cost of an increase in mean male–female relatedness from 0.047 to 0.050 (+5.5%; Fig. 4). Nineteen of the 22 tanks held a closely related male group (mean same-sex relatedness ≥ 0.125), against 13 of 22 at *w*_coh_ = 0. Higher weights gave diminishing returns in male–male relatedness while male–female relatedness kept rising, with a clear inflection at *w*_coh_ = 1 (Fig. 4; tank-level distributions in Fig. S6). Clustering females instead raised mean within-tank female–female relatedness by 40% (0.15 to 0.21) at *w*_coh_ = 0.25, for a similar rise in male–female relatedness (0.045 to 0.048, +5.5%), with 19 of 22 tanks holding a closely related dam group (Fig. 4, right; Fig. S7). Clustering males instead left female–female relatedness unchanged (0.153 vs 0.149), so the gain is specific to clustering the dam side.

**Fig. 4.**
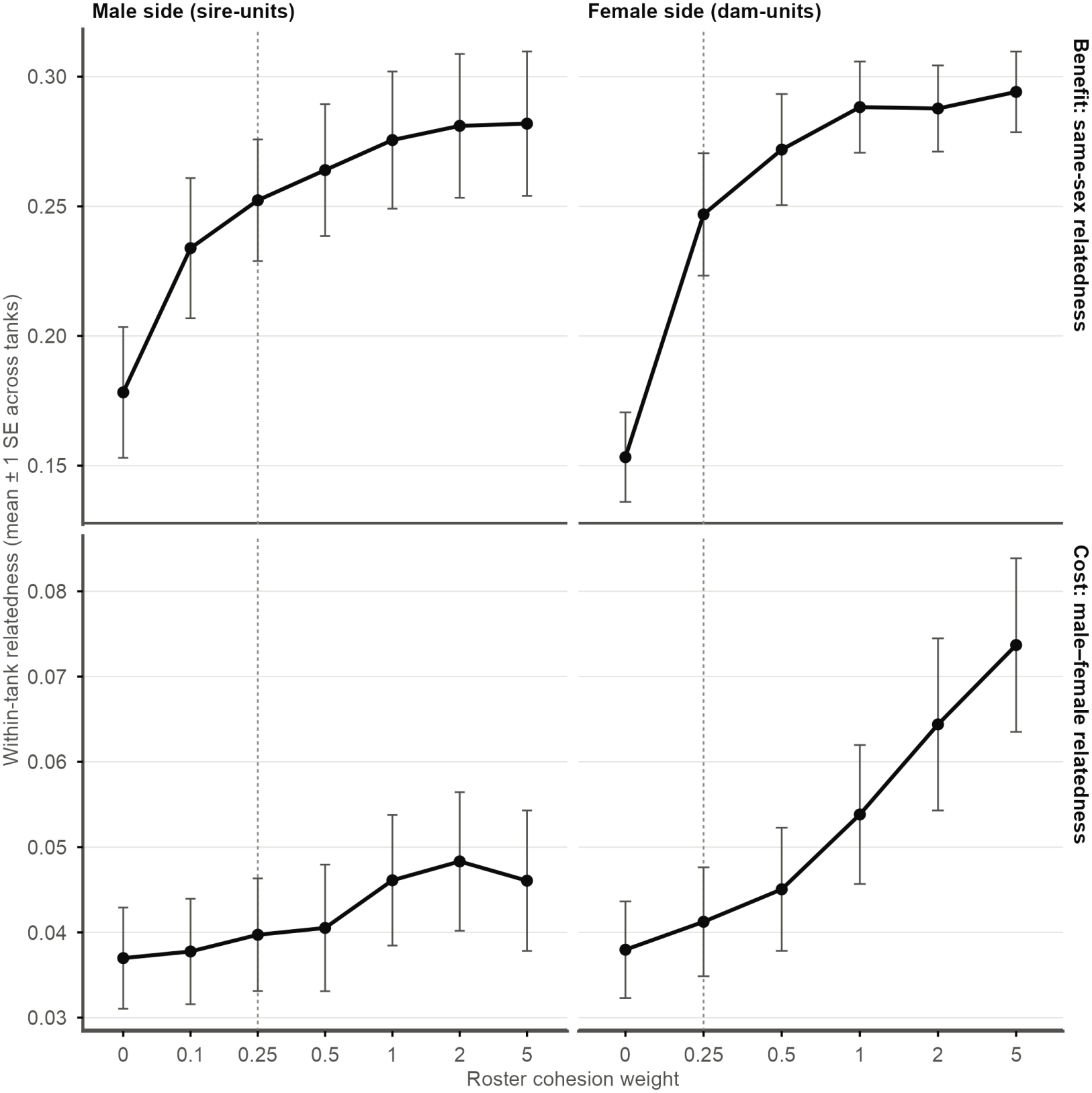
The cohesion reward trades same-sex relatedness against male–female relatedness across weights, for male (sire-unit) and female (dam-unit) clustering. Based on 22 tanks from Melbourne Zoo. Each point is one run at that weight (mean ± 1 SE of per-tank pooled pairwise relatedness). Left: clustering males; right: clustering females. Top: Within-tank same-sex relatedness (“benefit”); bottom: within-tank male–female relatedness (“cost”). Dashed line represents demonstration weight (*w*_coh_ = 0.25) where the cost yields highest benefit.

#### Transfer cost

Every transfer weight we tested filled all 618 slots, differing only in the number of cross-institution transfers. About 20 transfers were mandatory, because two institutions could not fill their tanks with the right balance from their own animals. Allowing unlimited transfers decreased relatedness by 45%, with diminishing returns (Fig. S8): per-tank mean male–female relatedness fell from 0.040 at *w*_tr_ = 0.1 (20 moves) to 0.033 at *w*_tr_ = 0.02 (35 moves), 0.028 at *w*_tr_ = 0.005 (76 moves) and 0.022 at *w*_tr_ = 0 (363 moves). In practice *w*_tr_ lets the user identify the few high-value transfers rather than commit to a full reshuffle.

## Discussion

GroupBreedR yielded a valid allocation at every simulated size tested, up to 128 groups (1,600 individuals), whereas cobreeder exceeded the memory limit at that size and returned no allocation. On the published pygmy perch example dataset, GroupBreedR produced allocations with lower relatedness than SWINGER, and returned an allocation for the frog dataset when SWINGER could not. On the frog dataset, GroupBreedR produced allocations of comparable quality to cobreeder given 2 h and eight workers, while using a fraction of the time and memory. Both tools yielded allocations with lower mean within-enclosure relatedness than the pre-genomic and genomically informed hand-picked allocations at three SCF institutions.

### Benchmarking performance and scalability

As an exact solver, cobreeder is guaranteed to find the optimum given enough time, but its time and memory demands rose steeply with problem size, which future versions may improve. The practical advantage of GroupBreedR is that it returns a good allocation within minutes on a standard computer at every scale a CBP is likely to need.

On the SCF dataset, cobreeder with eight workers and 2 h produced allocations with lower relatedness than GroupBreedR at HS and MZ, and the same relatedness at TZ (the largest empirical dataset), and the differences at HS and MZ were consistent across replicate runs. cobreeder’s advantage depended on the time and memory the users give it. At TZ, it took hours to reach the GroupBreedR mean, and with a single worker, the analogue of a modest laptop, it was worse than GroupBreedR at MZ and TZ even after 2 h. GroupBreedR completed every run within minutes using a small fraction of the memory, whereas on these datasets cobreeder never proved optimality, so its exactness was not realised here.

SWINGER failed on the frog data because no relatedness threshold was both lenient enough to admit a valid grouping and strict enough for its group assembly to finish within 50 GB. Because many pairs of frogs have low relatedness, even strict thresholds allow many pairings, and no threshold cleanly separates a usable set of groups.

### Validation

Across three institutions, GroupBreedR produced lower mean within-tank male–female relatedness than hand-picked allocations from the same genomic data, reducing relatedness in 31–37 of 42 tanks across 20 repetitions, so the mean was not driven by a few large reductions. A human refines an allocation by hand within a relatively small part of the solution space, whereas simulated annealing explores far more of it in much less time. Both genomically informed allocations outperformed random chance. To our knowledge, this is the first group-allocation tool validated against multi-institutional allocations with over 100 individuals. cobreeder was validated with a captive breeding programme of 51 Galápagos giant tortoises and SWINGER with 63 southern pygmy perch (Forshaw et al., 2025; Sandoval-Castillo et al., 2017). However, we acknowledge that captive breeding programmes with a large number of individuals are rare, as most threatened species have a low number of individuals by definition.

The gain from genomically informed reallocation depended on the pre-genomic scheme it replaced. The pre-genomic allocations follow a Maximal Avoidance of Inbreeding scheme that allows crosses only between individuals from different source populations (bogs, swamps or creeks), assuming these are unrelated (Lees et al., 2013). Where the scheme’s source populations are well separated genetically, as at HS and TZ, relatedness was already well below random and reallocation only marginally decreased mean relatedness. However, when founders come from spatially clustered sites, as is the case at MZ, the assumption is violated and reallocating almost halved within-tank relatedness. We recommend practitioners use GroupBreedR as a first-pass allocation and refine it by hand.

### Extending the objective

Skew-weighting dispersed dominant sires across more MZ tanks and lowered their relatedness to co-housed females, but it redistributes relatedness risk across more tanks rather than removing it. Whether that is appropriate depends on information beyond genetics: dominant males do not necessarily carry the best genes (Byrne et al., 2021; Kelleher et al., 2021), the evidence that sexual-selection-informed management improves captive outcomes is equivocal (Chargé et al., 2014), and egg count is only a proxy for mating success. A programme can therefore leave skew unweighted, use the argument must_allocate to guarantee a known dominant sire a place, or weight by egg count when prioritising reproduction, and the choice may change between seasons (Supplementary Discussion).

Cohesion weighting clusters kin within a tank. On the male side, even if one male dominates mating (Moore et al., 2008), his tank-mates are close kin and would give similar offspring in a future grouping decision, so offspring can be managed as a group without resolving paternity. On the female side it addresses the corroboree-frog-specific problem that dam identity is difficult to determine, at a modest cost in male–female relatedness. In this case, much higher weights add little female–female relatedness for a steep male-female relatedness incease, so programmes should tune the weight to their tolerance for male–female relatedness. This suits managers already using, or considering, a multi-sire or multi-dam joining design (Jamieson et al., 2026; Lees et al., 2013). The transfer-cost term only flags which moves would be worth making genetically without considering other costs such as transport, quarantine and disease risk, which may make some flagged moves impractical. Because transfer_cost is set per individual, managers can charge more to move animals that are harder or riskier to transport.

GroupBreedR also complements genomic selection. A recent SCF study used AlphaMate to build a pairwise mating plan (on simulated data) that selects for disease resilience (Davidson et al., 2026; Gorjanc & Hickey, 2018), but the frogs most effectively breed in groups (McFadden et al., 2013). In this case, GroupBreedR could place the individuals chosen by such a selection stage into enclosures, with must_allocate guaranteeing their places, so that selection for genetic gain and allocation for low within-tank relatedness can be applied together.

### Caveats

We highlight three caveats. First, GroupBreedR takes sex as given and cannot detect a mislabelled individual. Where sex is uncertain, users can estimate genotypic sex from sex-linked markers (Robledo-Ruiz et al., 2023), but only reliably with enough known-sex reference individuals and good genotype coverage. When in doubt, we recommend setting those individuals aside and placing them once their sex is confirmed. Second, the objective is only as reliable as the relatedness matrix. Genotyping batches that differ in sequencing read depth can differ in call quality and so bias GRM-based relatedness. We used EMIBD9 throughout, but GroupBreedR accepts any symmetric relatedness matrix, including pedigree kinship or a pairwise measure of shared runs of homozygosity (Clarke et al., 2026), but we did not test these. Because the weights are relative to the scale of the matrix, they may need retuning with a different measure. Third, simulated annealing does not guarantee an optimal solution, and allocations should be treated as a starting point. Hard constraints on capacity and sex ratio are enforced exactly, but the software cannot weigh animal health, behaviour or individual preference, and the knowledge of CBP staff is irreplaceable.

### Using GroupBreedR

GroupBreedR is designed for the people who need to make group allocations in CBPs. It requires a symmetric relatedness matrix, a list of candidates with their identity and sex, and the number and composition of groups to form. Calling allocate_groups_multistart() then returns the best allocation from several independent searches. Users can also specify constraints like enclosure capacity limits, sex-ratio limits, individuals that must be placed, and an existing allocation to be used as a starting point. Because the software runs in minutes on a standard computer, managers can rerun it as their candidate pool changes (e.g. as animals mature, die or become unavailable), and compare options before moving any animals. It is free, written in R with no external dependencies, fits into existing population genetics workflows, and is available on GitHub (https://github.com/stiatragul/GroupBreedR). Although we demonstrate it on SCF, minimising relatedness among animals that share an enclosure is a common problem for any group-breeding species, and GroupBreedR offers those programmes a practical place to start.

## Acknowledgements

This work was funded by the Australian Research Council through Discovery Grant DP260100283 and a DCCEEW Saving Native Species (Priority Species) Grant SNSPA000296. We are grateful to our southern corroboree frog conservation partners at Taronga Zoo and Zoos Victoria (Melbourne Zoo and Healesville Sanctuary). We thank Ryan Moes (MZ), Michael McFadden (TZ) and Megan Lane (HS) for sharing their insights on southern corroboree frog husbandry, reproductive biology and breeding allocations at their institutions. ST thanks Emily Stringer and Bernd Gruber for help with the initial conceptualisation of the project, and Jordan Douglas for feedback on the manuscript. We thank Matthew Forshaw for a swift and constructive response to our report of a scaling issue in cobreeder, which he fixed within days and improved the benchmark comparison in this paper. We also thank the Phylo-Macro-Snack group at the Division of Ecology and Evolution at the Australian National University, for helpful comments, feedback, and snacks.

