## Supplementary Material for "GroupBreedR: using simulated annealing to optimise group allocation in captive breeding programmes"

**References** **25**

### Supplementary Tables

Table S1. Sample sizes for the Southern Corroboree Frog (SCF) captive breeding programme, by institution. All genotypes is every individual with a genotype that passed DArTseq quality filtering, regardless of sex or life status. Total eligible is the candidate pool after filtering out individuals that are dead, missing, or released, or whose sex is unknown or uncertain. Female and Male columns are the sex split of Total eligible.

| Institution | All genotypes | Total eligible | Female | Male |
| --- | ---: | ---: | ---: | ---: |
| Healesville Sanctuary | 141 | 113 | 48 | 65 |
| Melbourne Zoo | 236 | 231 | 128 | 103 |
| Taronga Zoo | 375 | 339 | 160 | 179 |
| **Total** | **752** | **683** | **336** | **347** |

Table S2. `cobreeder` benchmark on male–female relatedness at the 2-hour budget: mean (range) over 20 `GroupBreedR` repetitions and six `cobreeder` runs per worker count, with time, peak memory (maximum resident memory in the first 2 h) and `cobreeder`'s relative optimality gap, (best solution — proven lower bound) / best solution, where 1 means no useful bound was proved and 0 means proven optimal. The hand-picked allocation is a single allocation.

| Institution | Method | $n$ | Mean $r$ (range) | Time (mm:ss) | Peak RAM (GB) | Rel. gap |
|---|---|---:|---:|---:|---:|---:|
| Healesville Sanctuary | Hand-picked | 1 | 0.074 | – | – | – |
| Healesville Sanctuary | GroupBreedR | 20 | 0.031 (0.028–0.034) | 01:57–02:00 | 0.15 | n/a |
| Healesville Sanctuary | CP-SAT (1 worker) | 6 | 0.033 (0.026–0.051) | 120:00 | 0.23–0.39 | 1.00 |
| Healesville Sanctuary | CP-SAT (8 workers) | 6 | 0.026 (0.025–0.027) | 120:00 | 1.35–2.20 | 1.00 |
| Melbourne Zoo | Hand-picked | 1 | 0.091 | – | – | – |
| Melbourne Zoo | GroupBreedR | 20 | 0.049 (0.047–0.050) | 06:16–06:41 | 0.15 | n/a |
| Melbourne Zoo | CP-SAT (1 worker) | 6 | 0.081 (0.067–0.091) | 120:00 | 0.54–0.60 | 1.00 |
| Melbourne Zoo | CP-SAT (8 workers) | 6 | 0.040 (0.039–0.041) | 120:00 | 3.30–4.15 | 1.00 |
| Taronga Zoo | Hand-picked | 1 | 0.060 | – | – | – |
| Taronga Zoo | GroupBreedR | 20 | 0.023 (0.022–0.024) | 04:43–04:51 | 0.17 | n/a |
| Taronga Zoo | CP-SAT (1 worker) | 6 | 0.067 (0.064–0.067) | 120:00 | 1.02–1.04 | 1.00 |
| Taronga Zoo | CP-SAT (8 workers) | 6 | 0.023 (0.022–0.024) | 120:00 | 4.93–5.26 | 1.00 |

Table S3. Scalability on simulated data: forming 2–128 breeding groups of 5 females + 5 males, each from a candidate list 25% larger than the number of slots. Mean relatedness over co-housed male–female pairs, with the range over six runs of each tool; wall time and peak memory are also ranges over runs (each run alone on the machine). `GroupBreedR`: five restarts of 200,000 iterations in parallel on five cores. `cobreeder`: eight workers, 2-hour limit, 50 GB memory limit. Where `cobreeder` ran out of memory with an allocation, the mean is over the allocation held when it was killed.

| Groups | Pool | Tool | Runs | Mean $r$ (range) | Wall time (mm:ss) | Peak RAM (GB) | Outcome |
|---:|---:|---|---:|---:|---:|---:|---|
| 2 | 26 | GroupBreedR | 6 | 0.036 (0.035–0.042) | 00:06–00:17 | 0.31 | completed |
| | | `cobreeder` | 6 | 0.035 (0.035–0.035) | 00:07–01:17 | 0.11–0.12 | 6 proved optimal |
| 4 | 50 | GroupBreedR | 6 | 0.026 (0.024–0.029) | 00:11–00:27 | 0.31 | completed |
| | | `cobreeder` | 6 | 0.021 (0.021–0.021) | 120:00 | 0.59–0.66 | 6 reached 2 h |
| 8 | 100 | GroupBreedR | 6 | 0.018 (0.017–0.020) | 00:19–00:38 | 0.33 | completed |
| | | `cobreeder` | 6 | 0.014 (0.013–0.015) | 120:00 | 1.13–1.28 | 6 reached 2 h |
| 16 | 200 | GroupBreedR | 6 | 0.013 (0.013–0.014) | 00:41 | 0.38 | completed |
| | | `cobreeder` | 6 | 0.011 (0.010–0.012) | 120:00 | 4.29–4.98 | 6 reached 2 h |
| 32 | 400 | GroupBreedR | 6 | 0.011 (0.011–0.011) | 01:39–01:45 | 0.46 | completed |
| | | `cobreeder` | 6 | 0.013 (0.012–0.014) | 120:00 | 9.14–17.86 | 6 reached 2 h |
| 64 | 800 | GroupBreedR | 6 | 0.012 (0.012–0.012) | 04:50–04:55 | 0.59 | completed |
| | | `cobreeder` | 6 | 0.024 (0.023–0.024) | 120:00 | 23.81–25.33 | 6 reached 2 h |
| 80 | 1000 | GroupBreedR | 6 | 0.013 (0.012–0.013) | 06:57–07:10 | 0.59 | completed |
| | | `cobreeder` | 6 | 0.030 (0.030–0.031) | 120:00 | 34.58–36.16 | 6 reached 2 h |
| 100 | 1250 | GroupBreedR | 6 | 0.013 (0.013–0.013) | 08:52–09:27 | 0.68 | completed |
| | | `cobreeder` | 6 | 0.042 (0.037–0.048) | 68:47–120:00 | 50.00 | 2 reached 2 h; 4 out of memory (69–100 min), allocation returned |
| 128 | 1600 | GroupBreedR | 6 | 0.014 (0.014–0.015) | 13:41–14:04 | 0.73 | completed |
| | | `cobreeder` | 6 | none | 01:31–01:37 | 50.00 | 6 out of memory (about 1.5 min), no allocation |

### Supplementary Figures

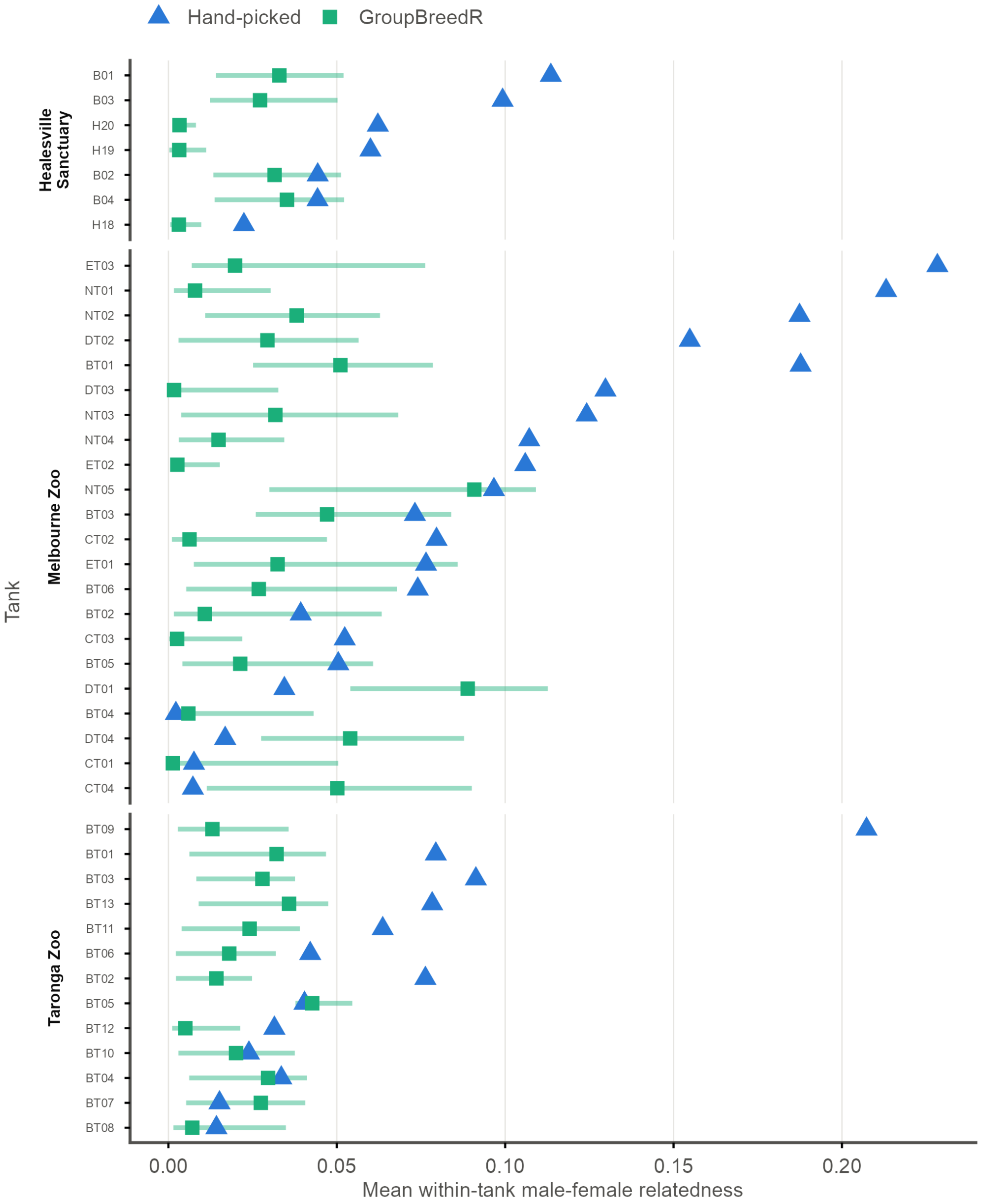

Figure S1. **`GroupBreedR` lowers within-tank relatedness tank by tank, not through a few outliers.** Each row is one breeding tank. The blue triangle is the hand-picked 2026 allocation; the green square is the median of 20 `GroupBreedR` repetitions and the green bar their range, each scored as the mean EMIBD9 relatedness over that tank's male–female pairs. The median `GroupBreedR` allocation is lower (further left) in 36 of 42 tanks.

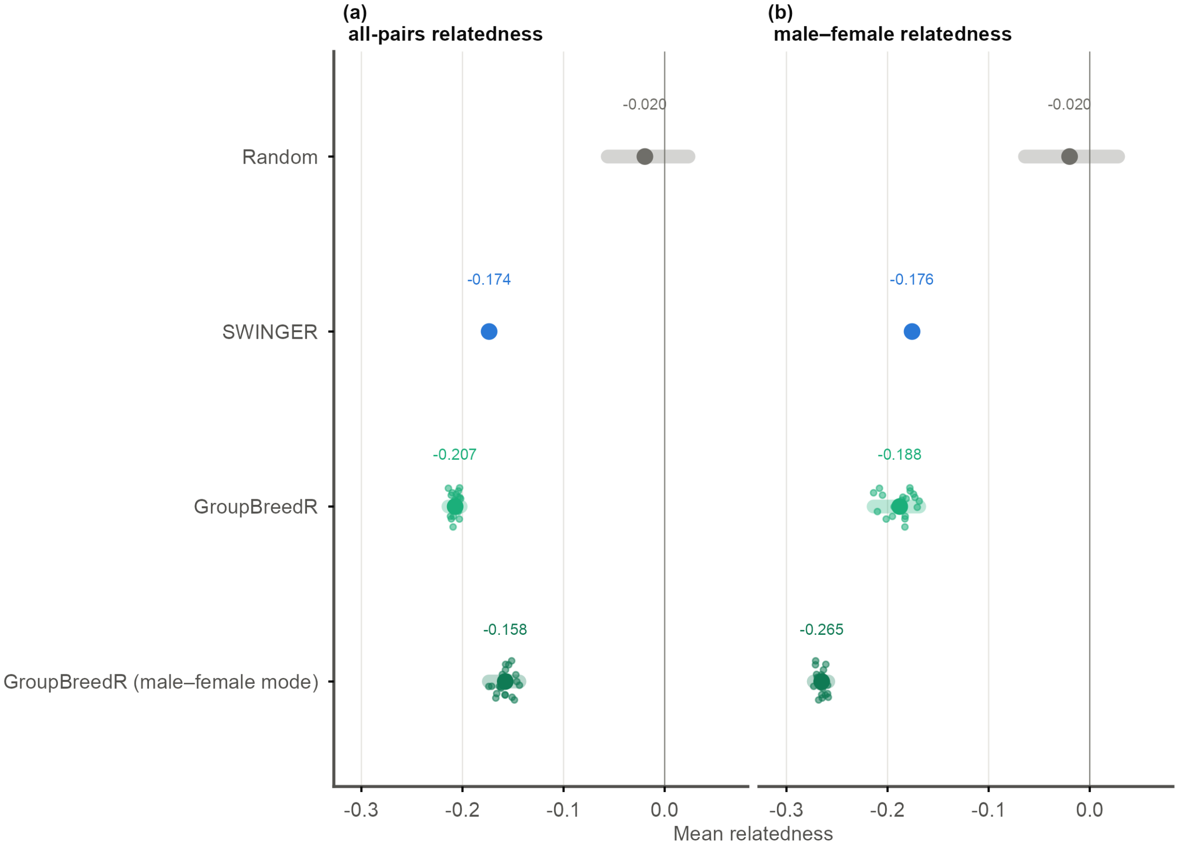

Figure S2. **`GroupBreedR` reproduces SWINGER’s published example.** We used both to form 11 breeding groups of 2 females + 2 males from the 63 southern pygmy perch founders of Sandoval-Castillo et al. (2017) (44 of 63 placed). Points represent the mean within-group relatedness. (a) the mean over all within-group pairs, and (b) the mean over within-group male–female pairs only. For Random, the point is the mean and the grey band the 95% interval of 1,000 random groupings of the same individuals. For `GroupBreedR`, the large point is the mean of 20 repetitions with different seeds, the band their range, and the small points the individual repetitions. Pairwise relatedness values are negative because it uses a different estimator reported in Sandoval-Castillo et al. (2017).

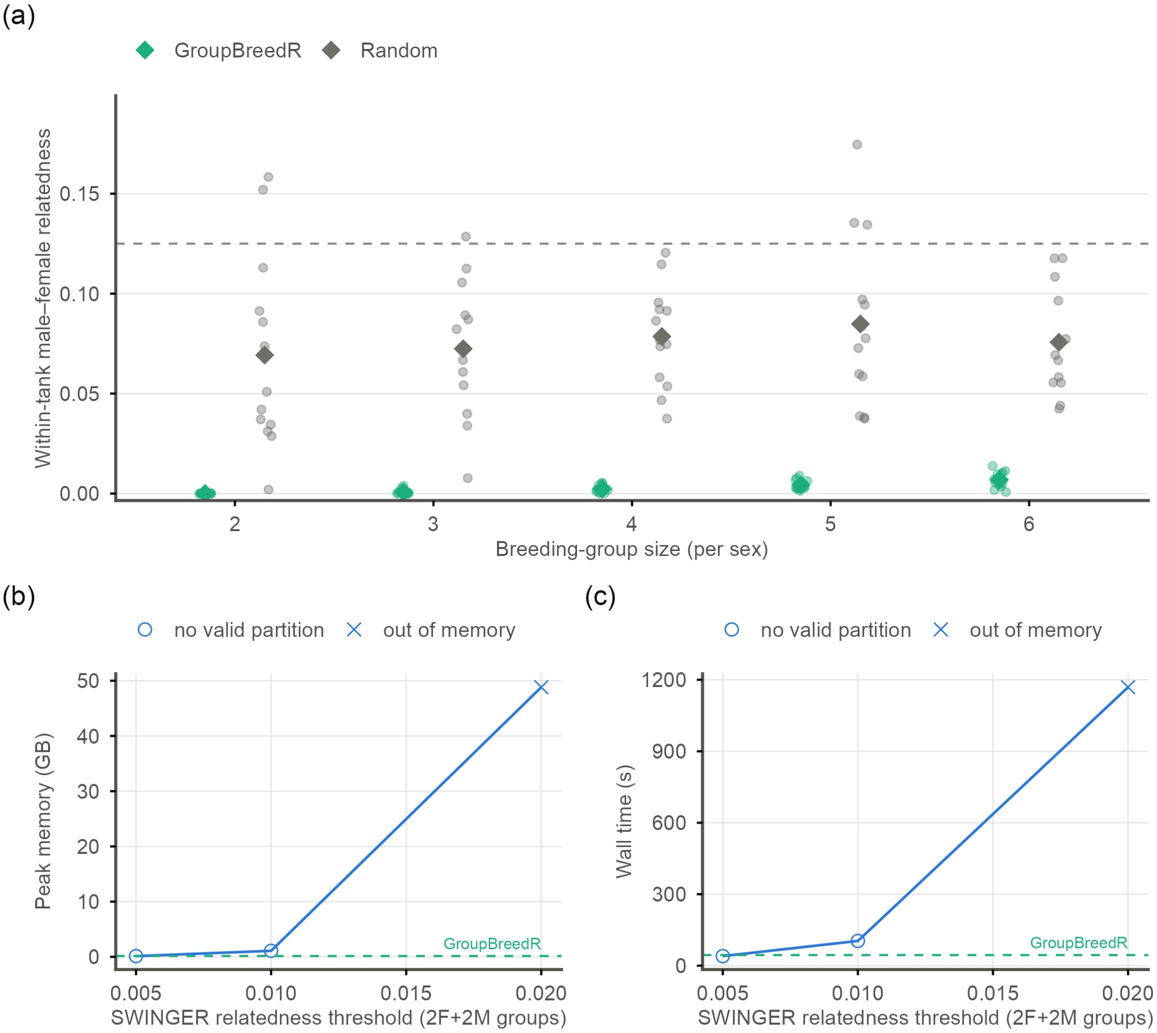

Figure S3. **SWINGER cannot complete valid allocations on the SCF dataset.** We used both tools to form 13 breeding groups from the 2026 hand-picked TZ dataset ($n = 269$), at various group size. **(a)** Within-tank male–female EMIBD9 relatedness for `GroupBreedR` and a random allocator, by group size: one point per group, a diamond represents the mean male–female relatedness ; dashed line marks the half-sibling relatedness (0.125). SWINGER returned no allocation at any threshold or group size. **(b)** SWINGER’s peak memory and **(c)** wall time against its relatedness threshold.

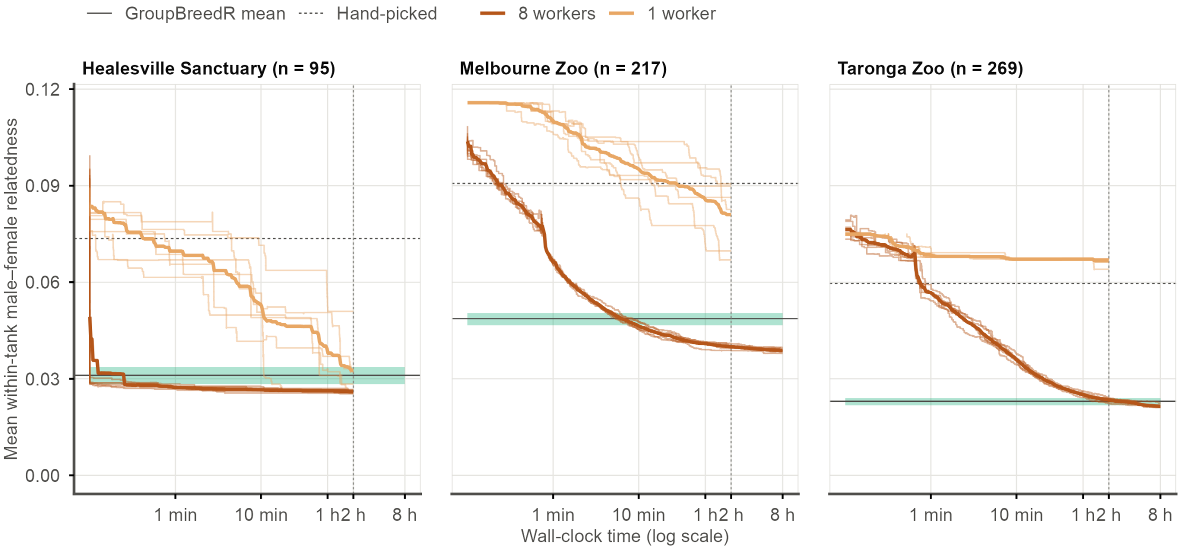

Figure S4. **`cobreeder`'s best allocation so far against time, with one and with eight workers.** Mean within-tank male–female relatedness for each of six runs (thin lines) and their mean (thick); eight workers ran for 2 hours at HS and up to 8 hours at MZ and TZ, one worker for 2 hours. Vertical dashed line: the 2-hour budget used in the main text. Horizontal reference lines: the mean (solid) and range (band) of 20 `GroupBreedR` repetitions, and the hand-picked allocation (dashed).

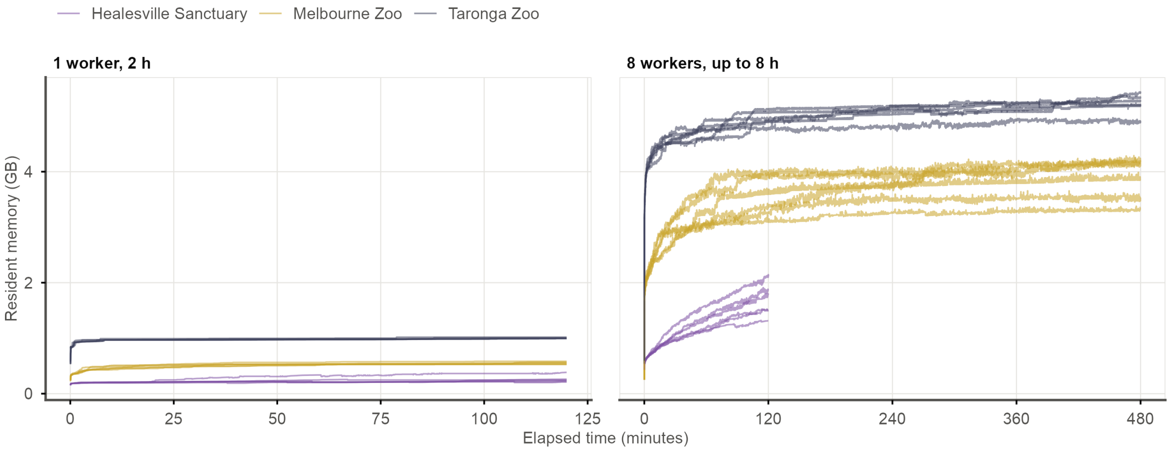

Figure S5. **`cobreeder`'s memory use on the three southern corroboree frog institutions.** Resident memory sampled every 2 s through model build and search, one thin line per run: one worker for 2 hours (six runs per institution) and eight workers for up to 8 hours (six runs; HS for 2 hours). Memory stays at a few GB at every institution, even over 8 hours.

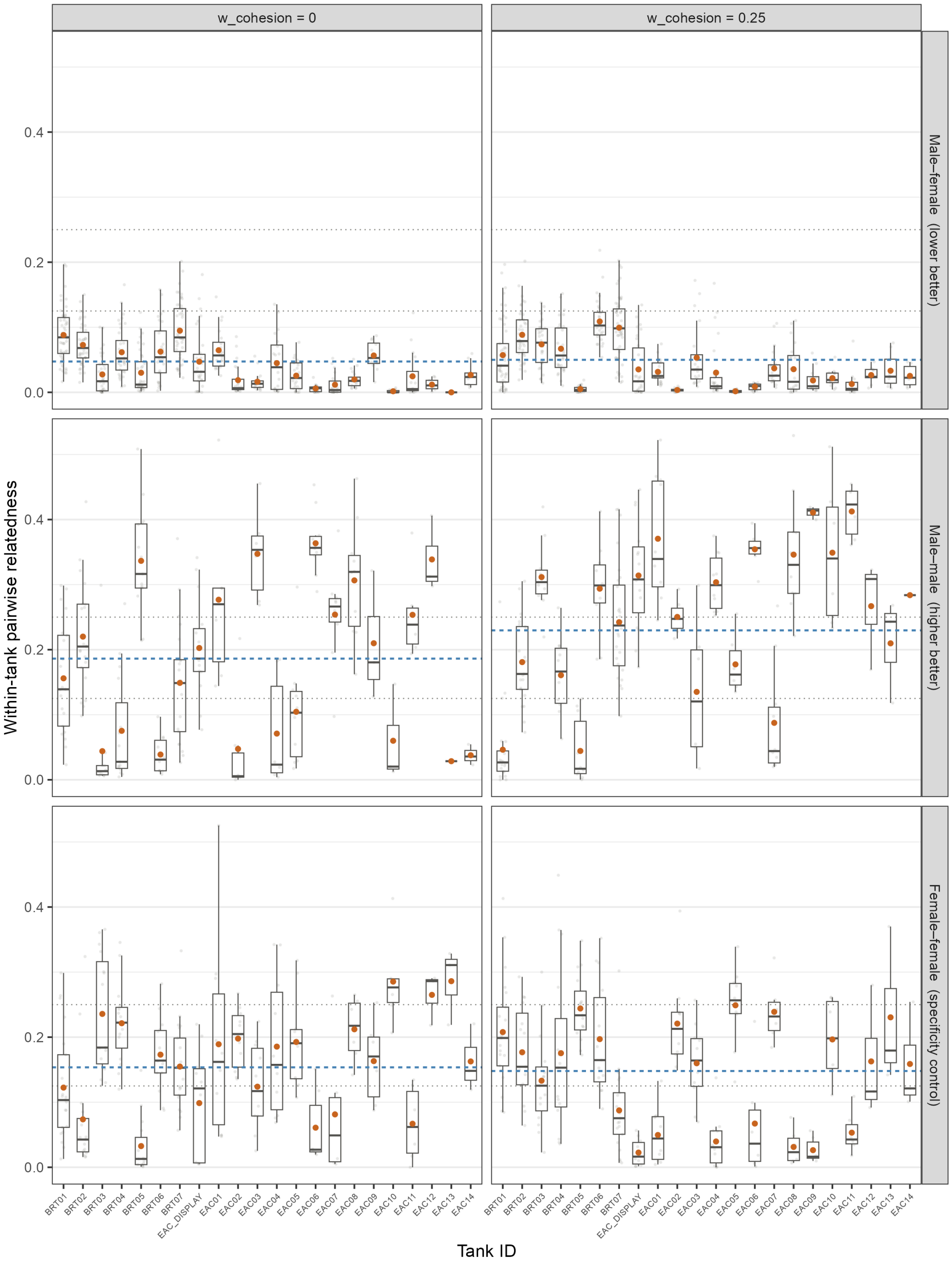

Figure S6. **The male-roster cohesion reward increases male–male relatedness at little cost to male–female relatedness.** `GroupBreedR` allocated the MZ candidates to their 22 tanks with $w_{\text{coh}} = 0$ (left) and with $w_{\text{coh}} = 0.25$ (right). Each box is one tank's within-tank pairwise relatedness; grey points represent individual pairs, the orange point is mean pairwise relatedness for the tank, and the dashed horizontal line is the mean over every pair in that panel. Dotted horizontal lines mark the half-sibling (0.125) and full-sibling (0.25) relatedness levels. Top: male–female relatedness (lower is better). Middle: male–male relatedness (higher is better). Bottom: female–female relatedness. The two columns are independent allocation runs.

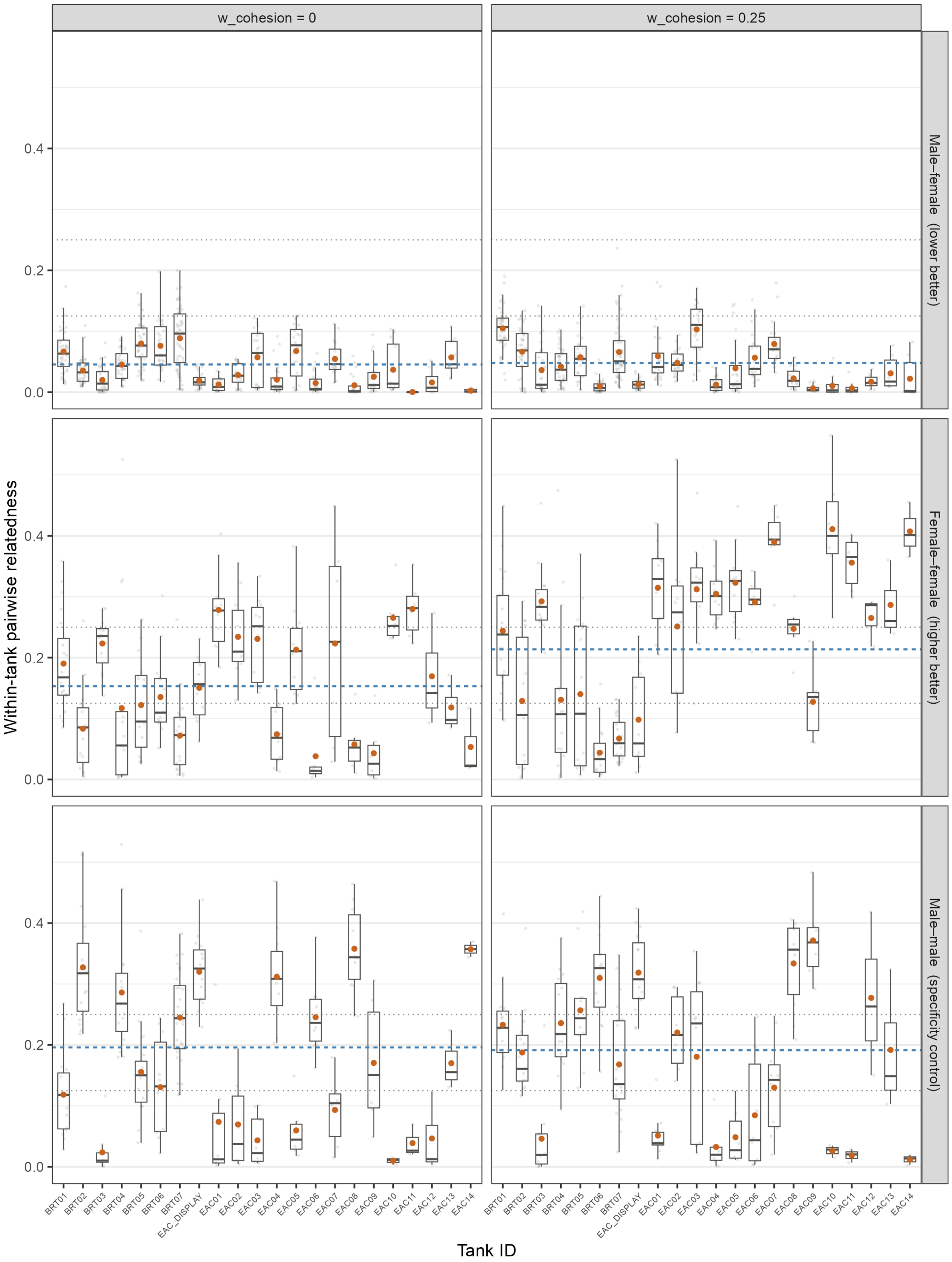

Figure S7. **The female-roster cohesion reward increases female–female relatedness at a comparable cost to male–female relatedness.** A separate allocation run from Figure S6 above (`cohesion_sex = "F"` rather than `"M"`), so tank membership differs between the two figures even though the tank IDs are the same 22 physical tanks. `GroupBreedR` allocated the MZ candidates to their 22 tanks with $w_{\text{coh}} = 0$ (left) and with $w_{\text{coh}} = 0.25$ (right). Each box is one tank's within-tank pairwise relatedness; grey points represent individual pairs, the orange point is mean pairwise relatedness for the tank, and the dashed horizontal line is the mean over every pair in that panel. Top: male–female relatedness (lower is better). Middle: female–female relatedness (higher is better). Bottom: male–male relatedness. Dotted horizontal lines mark the half-sibling (0.125) and full-sibling (0.25) relatedness levels. The two columns are independent allocation runs.

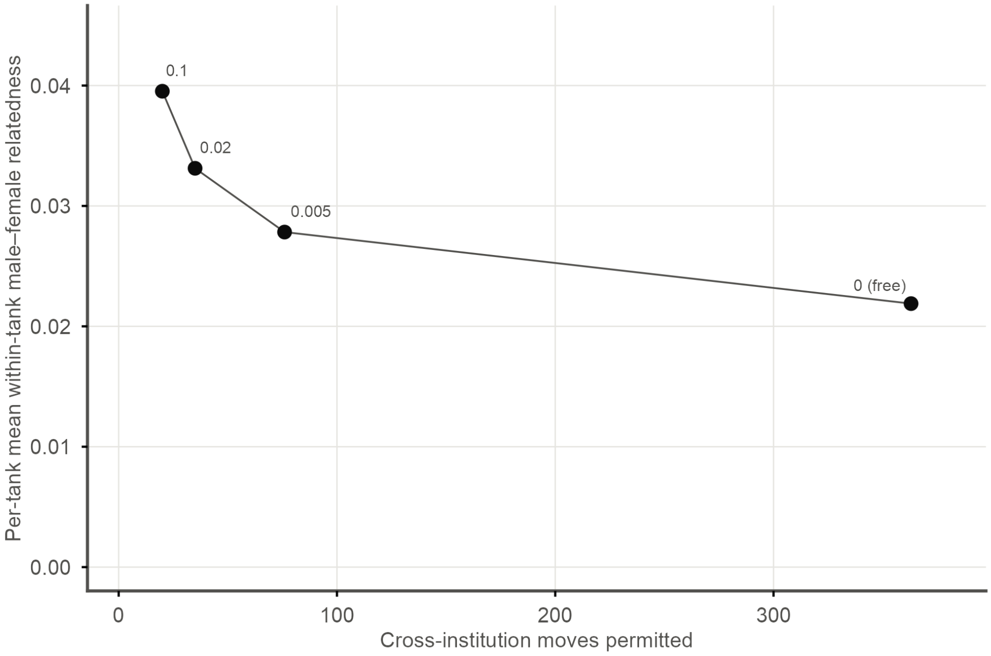

Figure S8. **The transfer weight trades cross-institution moves against within-tank relatedness.** Points are the four transfer weights tested, plotted as the number of placements that crossed an institution boundary against the per-tank mean within-tank male–female relatedness of the resulting allocation. All four allocations fill every slot.

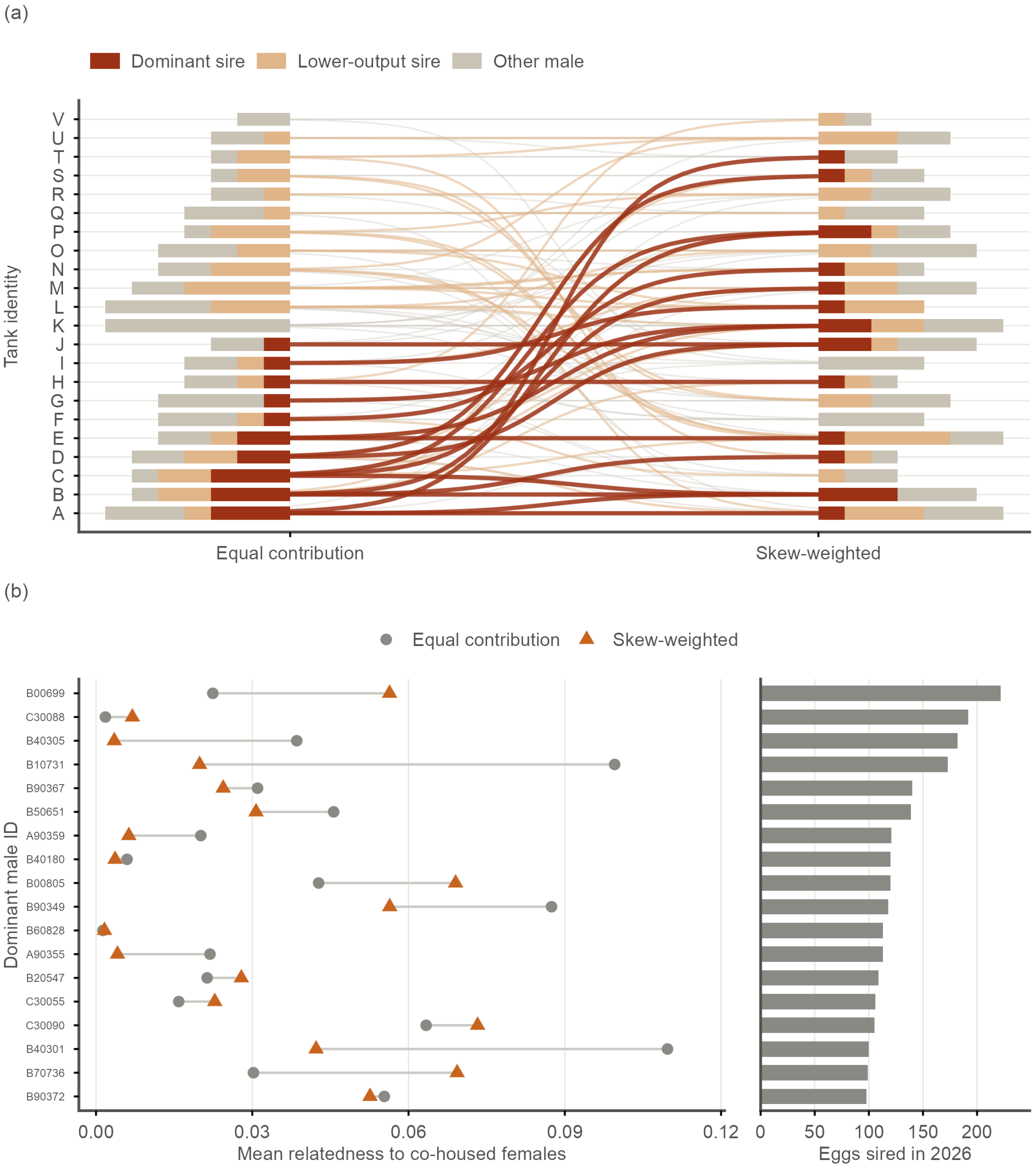

Figure S9. **Reproductive-skew weighting disperses the dominant sires and lowers their relatedness to the females they are housed with.** Melbourne Zoo allocations with every male weighted equally (grey) or by nest egg count (orange). **(a)** Tank membership of all 51 sires under each weighting, by output tier (dominant, lower-output, other male); lines link each male’s tank across weightings. **(b)** Each dominant sire’s mean relatedness to his co-housed females (left), ordered by 2026 egg count (right).

### Supplementary Methods

#### Sampling and SNP filtering

We collected tissue samplings from 765 captive southern corroboree frogs from three Australian institutions between 2022 and 2025: Taronga Zoo, Melbourne Zoo, and Healesville Sanctuary. These frogs included founders (wild-collected eggs) and F1 captive-born offspring. Metadata of sex and individual IDs were provided by the captive breeding programmes. All samples were genotyped by Diversity Arrays Technology (DArT; Canberra, Australia) via restriction enzyme-based reduced representation sequencing (DArTseq) using PstI and SphI restriction enzymes (Cruz et al., 2013; Kilian et al., 2012).

From the DArTSeq SNP genotyping data, we filtered for SNPs with read depth between 5 and 35, reproducibility threshold of 99%, a loci call rate of 90%. We also removed any individuals with < 60% complete data. From this, we filtered with a minor allele count (MAC) of 2 (SCF), and pruned for linkage disequilibrium ($r^2 < 0.2$). We used the resulting SNP dataset (SCF = 871 SNPs), genotyped across 752 SCF individuals (Table S1).

#### Validating against institutional allocations

We evaluated `GroupBreedR` by comparing its allocation against three other built from the same empirical candidate pools: (1) the pre-genomic status-quo allocation (Lees et al., 2013), (2) the genomically-informed hand-picked 2026 allocation, and (3) a random baseline. We did this for three institutions (HS, MZ, and TZ).

For each combination we kept the number and identity of individuals pinned at the hand-picked 2026 allocation ($n$ = 95, 217, and 269 for HS, MZ, and TZ, respectively). We also fixed the number of tanks and each tank’s capacity and required `GroupBreedR` to place all of them (`allow_unallocated` = FALSE). Since we set each tank’s capacity to its realised occupancy, no individual could be left out. The pre-genomic allocation is a separate, earlier allocation with its own individuals and tank layout (for example, 99 individuals in 7 tanks at MZ and 170 in 13 tanks at TZ, against 217 in 22 and 269 in 13 for the hand-picked allocation), so its tanks cannot be paired with those of the other allocations, and we use its pooled institution mean as a reference point. We used the EMIBD9 GRM and left energy weights at their default. We set each tank’s size target to its realised occupancy and sex-ratio targets to 50:50. Because the size target equals the occupancy on both sides, the size term is zero and total energy is driven only by the relatedness and sex-ratio terms.

We ran `allocate_groups_multistart()` with five restarts of 200,000 iterations from independent random starting allocations, in parallel on five cores, and kept the lowest energy result. Because the search is stochastic, we repeated this procedure 20 times on disjoint sets of random seeds and report the range across repetitions. We scored every allocation on the mean relatedness of its within-tank male–female pairs, reported both per tank and pooled across the institution. To determine if hand-picked and `GroupBreedR` allocations were better than chance, we generated 1,000 random allocations per institution that preserved each tank’s occupancy and the eligibility rules (individuals were shuffled among tanks irrespective of sex) and scored every draw on the same pooled metric. We report the mean and 95% interval (2.5th–97.5th percentiles) of this null distribution, and the proportion of draws at or below each allocation’s relatedness.

#### Benchmarking against SWINGER

We benchmarked the published Perl SWINGER (Sandoval-Castillo et al., 2017), not the more recent `swingeR` R re-implementation. The Perl program assembles groups greedily and auto-tunes its thresholds, and stays tractable on problems where the R re-implementation’s exhaustive `combn()` enumeration cannot; every claim here is about the Perl. We confirmed our harness by reproducing the original paper’s analysis (11 groups of 2 females + 2 males from its 63 southern pygmy perch founders, recovering the published auto-tuned thresholds and mean-relatedness solutions). We used SWINGER v0.92 and turned its internal-relatedness filter off (`-ir 1`), as we had no estimates of internal relatedness. On the perch data `GroupBreedR` counted all within-group pairs (`relatedness_pairs = "all"`), as SWINGER does. In the group-size sweep below it counted male–female pairs only, with five restarts of 200,000 iterations.

**Group-size and threshold sweep.** We asked SWINGER to form 13 breeding groups from the 269 hand-picked Taronga individuals at group sizes of 2 to 6 per sex, at fixed relatedness thresholds from 0.005 to 0.02, with a one-hour wall-clock limit per run and a 50 GB memory cap. We used fixed thresholds because SWINGER’s auto-tuning mode did not converge on this pool within the time limit even for the smallest groups: it adjusts the threshold by a few percent per pass and re-enumerates from scratch each pass, and on the 269-individual subset the starting threshold sits too far from a feasible one for that adjustment to reach it. SWINGER returned no allocation at any combination we tried. For 2 + 2 groups, a threshold of 0.005 gave a fast “not enough compatible groups” (40 s, 0.14 GB) and 0.01 the same (102 s, 1.1 GB) — no set of 13 non-overlapping 2 + 2 groups is below those caps — while a threshold of 0.02 let through enough candidate groups that the pairwise-compatibility map increased in size until the run reached the 50 GB cap after 19.5 min. Larger group sizes are strictly harder on both counts, so the sweep stopped at the first non-completing size for each threshold. We ran the same sweep on the smaller Healesville dataset ($n = 95$, 7 groups), thresholds 0.005 to 0.15. There the pattern was the same but shifted: thresholds of 0.05 and below stayed tractable (under 3 GB) but admitted no valid set of 7 groups, and thresholds of 0.075 and above hit the 50 GB memory limit (after 17–19 min, well inside the one-hour limit) before determining feasibility. So on neither dataset is there a threshold that both admits a solution and can be searched — the memory cost and the feasibility floor cross over each other, leaving no operating point. All outcomes, wall times and peak memory are in `results/swinger_scf_summary.csv` in the code and data archive.

**Tool-specific scoring.** SWINGER ranks candidate solutions on the mean relatedness over all within-group pairs and offers no way to target male–female pairs specifically; where a quality comparison is possible it should be read as a comparison on a metric SWINGER does not itself optimise.

#### Benchmarking against `cobreeder`

The main-text Methods summarise the `cobreeder` benchmark. The full procedure for the worker-count, time-budget and longer-budget runs was as follows.

For each institution we ran `cobreeder` at two worker (i.e. CPUs) counts on the same Linux workstation (13th Gen Intel(R) Core(TM) i9-13900K): a single search worker to represent a modest desktop computer with no parallel computing, and eight workers to represent a capable multi-core machine. `cobreeder` is deterministic when using one worker (when using the same starting seed) and stochastic with several workers, so we ran every institution and worker count six times: the original run plus five different seeds.

Following Forshaw et al. (2025), we pre-placed one highly unrelated individual (the one with the lowest median relatedness to the rest of the population) in a fixed tank throughout to partially reduce the search space. `cobreeder` minimised the male–female objective of Forshaw et al. (their equation 8), the sum of squared relatedness over the male–female pairs that share a tank, with relatedness multiplied by 1,000 and rounded to integers. Its six runs used solver seeds 100–105.

Every `cobreeder` run, here and in the scalability analysis, had a 2-hour time limit and a 50 GB memory limit. We chose 2 hours as a time a user could reasonably wait for a single allocation, and 50 GB assuming a workstation with 64 GB of memory of which about 14 GB is in use by the operating system and other work. The limit was enforced with a kernel memory cap on the whole process (the solver’s own memory option is not enforced in the OR-Tools build we used), so a run that reached the cap was killed by the operating system. CP-SAT is an anytime solver: it can be stopped at any point after it first finds a feasible allocation and returns the best allocation found so far (the incumbent). We logged every improving incumbent and scored it on mean male–female relatedness, so every run gives the whole curve of quality against time (Fig. S4) as well as its value at 2 hours. We sampled resident memory every 2 s and report the maximum up to 2 hours for every run, taken in the same way for runs that continued to 8 hours. We also recorded elapsed wall time and peak memory use for each repetition of `GroupBreedR`. For every run we recorded the allocation’s mean male–female relatedness, whether an allocation had been returned at all, the run’s peak and over-time memory, and — for `cobreeder` — how close it came to proving its answer optimal (the relative gap between the best allocation and the proven lower bound, which was 1, i.e. no useful bound, at 2 hours in every run).

To characterise if more time can improve solution quality, we additionally continued the eight-worker runs at MZ and TZ to 8 hours, each with six runs including the original; at HS the eight-worker runs stopped at 2 hours because they had already levelled off.

#### Simulated data for the scalability analysis

We generated the candidate pools for the scalability analysis with `simulate_candidates()` in `GroupBreedR`. For $n$ candidates, the function assigns each a sex and one of 10 families at random (family membership is not balanced) and fills a symmetric relatedness matrix with a self-relatedness of 0.5 on the diagonal. We then set the sexes to alternate F, M, F, M, and so on so that every pool was exactly 50:50. Each off-diagonal value is drawn independently. Pairs within a family are drawn from a Beta(5, 15) distribution rescaled to a mean of 0.25. Pairs from different families are drawn from a Beta(0.6, 4.4) distribution rescaled to a mean of 0.07. The shape of the between-family distribution peaks at zero and has a long right tail similar to the real southern corroboree frog data, where most pairs are unrelated but a minority are close kin.

We calibrated these parameters to the empirical southern corroboree frog EMIBD9 relatedness matrix by matching the share of pairs in six relatedness bands ($\leq 0.02$, 0.02–0.05, 0.05–0.1, 0.1–0.2, 0.2–0.3 and $> 0.3$), rather than only the mean or median, using a grid search over the Beta shape parameters, the between-family mean and the number of families. With 10 families and a between-family mean of 0.07, the simulated shares (0.302, 0.190, 0.181, 0.190, 0.092 and 0.045) were close to the empirical ones (0.297, 0.188, 0.184, 0.202, 0.094 and 0.035), and 30% of pairs fell at or below 0.02 in both. The calibration was done at 10 families, so we used that number for every pool. All pools use the same generating parameters and seed (100); because the pool size changes with the number of groups, the pools are different matrices rather than subsets of one another.

The simulated matrices are a simplified representation for real relatedness we observed. Relatedness is drawn independently for each pair given the two individuals’ families, so there is no further pedigree structure, such as nested sibships or relatedness that carries from one pair to the next, that real populations have. We use the simulated dataset only to stress test how the tools scale with the size of the problem.

#### Optional objective terms

The three optional terms are introduced in the main-text Methods; this section gives the full description and demonstration set-ups. Each demonstration ran `allocate_groups_multistart()` with 50,000 iterations per restart: three restarts for reproductive skew, female cohesion and transfer cost, and eight for male cohesion. In the cohesion and transfer-cost runs, the numbers of males and females in a tank could differ by no more than a quarter of its capacity (rounded, and at least one). The scripts in the code and data archive give every setting.

**Reproductive skew.** In many group-breeding animals a few males sire a disproportionate share of the offspring, so an enclosure’s inbreeding risk is driven by its dominant males rather than by the group average (Elsner-Gearing et al., 2024; Gooley et al., 2018; Kelleher et al., 2022; Moore et al., 2008; Scott et al., 2023). Passing `allocate_groups()` a named vector of per-male dominance scores (`skew =`) weights each male’s contribution to $\bar{g}_k$ by his score instead of counting him equally, so the search works hardest to keep the likely sires unrelated to the females sharing their tank; this reweights $\bar{g}_k$ and adds no separate term. Scores are relative (so long as they are consistent), and males with no score take the mean score of the scored males in their enclosure. We demonstrated the weighting on the Melbourne Zoo candidates and their 22-tank 2026 layout, setting each tank’s capacity to the number of individuals housed in it that season. The 2026 Melbourne Zoo reproductive records give one recorded sire per clutch with a list of possible dams (the females then in the tank); we used the number of eggs in a male’s nest as his dominance proxy (for other taxa, offspring or mating-attempt counts serve the same role), treating males with no 2026 record as average rather than as non-breeders. We ran `allocate_groups_multistart()` twice with identical settings, differing only in whether the relatedness term was skew-weighted, then compared where the 18 dominant sires (top third of egg output) were placed and their mean relatedness to their co-housed females. A separate, simpler option (`must_allocate`) instead guarantees specific individuals (e.g. known good breeders) a place in the allocation regardless of relatedness cost, without altering the objective itself.

**Cohesion.** $\bar{c}_k$ is the mean relatedness among an enclosure’s same-sex occupants (males by default); it enters $E$ with a minus sign as a reward, pushing the search toward enclosures whose males, or females, are closely related. The goal is a multi-sire or multi-dam unit managed as one cohesive group (Jamieson et al., 2026): when same-sex occupants are close kin, it does not matter which member actually mates, since any prospective mate — and any future pairing decision for that member’s offspring — is about equally related to all of them. Future breeding decisions can then be made from tank membership alone, without re-genotyping, which is valuable when genotyping funding is not guaranteed and the candidate pool is large.

This benefit applies to both sexes, but confers additional benefit on the female side for corroboree frogs because an egg clutch’s sire can be identified but extremely difficult to identify its dam (there are multiple possible females). In principle, CBPs can recover maternity by genotyping every offspring, but a single male’s nest can hold tens to hundreds of eggs in a season, so doing this for every clutch is expensive and rarely practical. Cohesion offers a cheaper alternative: if the candidate dams are close kin, future pairing decisions for that clutch’s offspring can be planned without knowing which of them she was.

We demonstrated the cohesion term on the Melbourne Zoo candidates and their 22-tank 2026 layout, with each tank aiming at its intended headcount (220 in total, below the 260 physical capacity) and the default balanced sex targets (same GRM and within-institution defaults), running `allocate_groups_multistart()` with `allow_unallocated = TRUE` across $w_{\text{coh}} \in \{0, 0.1, 0.25, 0.5, 1, 2, 5\}$. We then compared the unweighted allocation ($w_{\text{coh}} = 0$) with a demonstration weight of $w_{\text{coh}} = 0.25$, chosen from the point where the gain in male–male relatedness levels off relative to its male–female cost (main-text Results). We ran the same comparison for the female side (`cohesion_sex = "F"`), reporting mean within-tank female–female relatedness against the same male–female cost. As a control, we repeated the comparison clustering the known sire instead (`cohesion_sex = "M"`) at $w_{\text{coh}} = 1$, to check that clustering males does not also raise female–female relatedness.

**Transfer cost.** Multi-institution captive breeding programmes may exchange animals to increase genetic diversity (Allen et al., 2010; Margan et al., 1998), but every move incurs costs such as transportation, disease risk, and stress to the animal (Frankham, 2008; Gray et al., 2022; Marinkovich et al., 2016). As such, CBPs must decide if the reduction of relatedness among their breeders is justified by the cost of transfers. Users supply each individual’s home institution (`institution`), the institution of each enclosure (`group_institution`) and a cost $t_i$ (`transfer_cost`) charged whenever individual $i$ is placed outside its home institution. For demonstration, we set $t_i = 1$. $w_{\text{tr}}$ (default 0) is the reduction in relatedness a move must deliver to be worth making. The term is inactive for within-institution runs. We demonstrated it by pooling all three facilities’ animals and tanks into one hypothetical 618-slot facility and letting the allocator place any of the 683 candidates anywhere, starting from the within-institution allocation (which fills only 601 slots, because HS is short of females and Melbourne Zoo short of males). We varied $w_{\text{tr}}$ over $\{0, 0.005, 0.02, 0.1\}$, recording the cross-institution moves and per-tank male–female relatedness at each, plus a no-transfer control ($w_{\text{tr}} \to \infty$).

### Supplementary Discussion

#### Extending the objective

Skew-weighting worked as intended on the Melbourne Zoo data, dispersing dominant sires across more tanks and lowering their relatedness to co-housed females, but at a cost: skew-weighting redistributes relatedness risk to more tanks rather than removing it. Whether that redistribution is appropriate requires further consideration than genetics alone. Dominant sires are dominant because females chose them. Female mate choice can track direct benefits, heritable “good genes,” or genetic compatibility with a given female (Neff & Pitcher, 2005). In the southern corroboree frog itself, genome-wide heterozygosity and MHC variation are associated with better survival and putative disease resistance (Kosch et al., 2017; Kosch et al., 2019). But dominant males are not guaranteed to have the best genes: a study on a closely related species (*Pseudophryne coriacea*) shows that offspring survival tracked parental genetic compatibility rather than either parent’s individual quality (Byrne et al., 2021), and in northern corroboree frog (sister species), male mating success was better predicted by an interaction between chytrid infection status and call traits than by any direct signal of genetic quality (Kelleher et al., 2021). How reliably any of this translates into better outcomes under captive conditions is also still an open question — Chargé et al. (2014)’s review of sexual-selection theory in captive management finds the evidence is insufficient across taxa to turn into firm guidelines, and reviews of purging specifically find it rarely delivers a significant fitness benefit even under favourable conditions (Boakes et al., 2007; Clarke et al., 2026). Neff et al. (2011) argues that preserving whatever process natural mate choice represents can matter more than equalising genetic contributions, if the goal is animals adapted to breed successfully rather than diversity measured from neutral markers. However, this is highly contested as Kardos et al. (2021) argue that prioritising functional variation over genome-wide diversity is often misleading and counterproductive, and that aiming to preserve broad genetic diversity remains the best method to prevent inbreeding depression and loss of adaptive potential. From a practical point of view, Martin-Wintle et al. (2019) showed that captive breeding programmes that force pairings that maximise pedigree-based diversity against an animal’s own preference often result in animals failing to breed.

Broadening sire contribution can help increase genetic diversity because a few sires dominating reproduction shrinks effective population size and accelerates diversity loss (Moore et al., 2008). Studies show that minimising mean kinship outperformed random mating and other protocols over 20 captive generations of an experimental mouse population (Willoughby et al., 2017), and genomically-informed pairings improved offspring survival in a real reintroduction programme (Hammerly et al., 2016). However, broadening contribution requires more than increasing breeders. Gómez-Carpio et al. (2026) note that redirecting paternity toward sires who are genetically similar to the incumbent, or to each other, only modestly increases allelic diversity. By default `GroupBreedR` incorporates skew-weighting in such a way that still minimises male-female relatedness so a dominant male’s contribution is redirected toward tank-mates he would already be kept unrelated to.

We acknowledge that egg count is only a proxy for mating success, since it does not capture how many females a male attracted or how many eggs hatched. Given this limitation, we do not treat skew-weighting as a correction that should always be applied. A programme prioritising maximum output from proven breeders in a given season can leave it unweighted, or use `must_allocate` to guarantee a known dominant sire a place regardless of relatedness cost. On the other hand, a programme prioritising long term genetic diversity can weight by egg count as demonstrated in this study. The choice may change between breeding seasons, for example between a season aiming to maximise the number of frogs for release to the wild and one building the next generation of captive breeders. Which weighting suits a given season is a judgement for CBP managers.

Cohesion weighting performed as expected on the Melbourne Zoo data. On the male side it reproduces multi-sire units: even if one male dominates mating (Moore et al., 2008), knowing exactly which unit-member bred matters less, because his unit-mates are close kin and would give a similar offspring for a future pairing decision. This does not broaden sire contribution within a unit, and whether it broadens contribution across the wider population is a separate question we did not test.

On the female side it does the same for the corroboree-frog-specific problem where dam identity is difficult to determine. Increasing kinship within a multi-dam unit means future pairing decisions for that clutch’s offspring can be planned regardless of which female actually laid it, at a modest cost of increasing within-tank male-female relatedness. A much higher weight slightly further increases female-female relatedness for a steep additional male-female relatedness cost, so CBPs should tune this setting, weighed against their tolerance for the resulting rise in male–female relatedness. This is helpful for managers already using, or considering, a multi-sire or multi-dam joining design (Jamieson et al., 2026; Lees et al., 2013).
